# Contribution of embryonically labeled Cx3cr1-lineage cells to adult fracture callus maturation

**DOI:** 10.64898/2026.11.27.769699

**Authors:** Choiselle Marius, Koji Ishikawa, Eijiro Shimada, Vijitha Puviindran, Puvi Nadesan, Tuyet Nguyen, Benjamin Alman

**Affiliations:** Duke University Department of Orthopedic Surgery, Durham, NC, 27710, United States; 308 Research Drive, Durham, NC, 27710

## Abstract

Roughly a third of the population sustains a fracture and impaired healing remains a clinical burden. Improving outcomes therefore requires a greater understanding of the cellular dynamics regulating healing. Previous work from our group and others identified embryonically derived Cx3cr1-lineage cells which can persist into adulthood, prompting us to use single-cell RNA sequencing and cell depletion for further characterization. We found that embryonically labeled cells persisted across multiple adult tissues and populated the fracture callus spanning 7- to 21 days post fracture. Single-cell transcriptomic profiling at 14 dpf also revealed an unexpectedly heterogeneous lineage-labeled population, and labeled cells exhibited distinct transcriptional programs. Functional depletion of embryonically labeled Cx3cr1-lineage cells altered callus formation and transcriptional states within the repair environment. These findings support functional roles for embryonically labeled Cx3cr1-lineage cells in fracture repair and demonstrate that their descendants are detectable across both hematopoietic and stromal populations during skeletal healing.

## INTRODUCTION

Bone fractures are among the most common musculoskeletal injuries and delayed or impaired healing remains a substantial clinical burden, particularly in aging populations ^1,2,3^. Successful fracture repair requires a tightly coordinated progression from early inflammation through vascularization, cartilaginous callus formation, osteogenesis, and remodeling. These phases depend on dynamic interactions among immune, stromal, vascular, and skeletal cell populations. Although the cellular composition of the fracture callus has become increasingly well characterized, the developmental origins of the cells that participate in repair, and the extent to which ontogeny contributes to their functional heterogeneity, remain incompletely understood.

Tissue regeneration depends on a carefully regulated inflammatory-to-regenerative transition, and disruption of this coordination can contribute to delayed healing or nonunion. Macrophages are recognized as critical regulators of skeletal repair, and their depletion can impair both endochondral ossification and bone regeneration following injury ^4,5,6^. However, even within this well-established population, developmental origin can contribute to heterogeneity. For instance, monocyte and macrophage lineage cells arise through distinct embryonic and adult hematopoietic waves, including through yolk sac-derived erythromyeloid progenitors and definitive hematopoiesis, and can subsequently give rise to tissue-specific populations with distinct transcriptional and functional properties^7,8^. More broadly, both innate and adaptive immune populations can arise from distinct developmental origins that can influence persistent differences in cellular behavior, transcriptional states, and response to injury ^9,10,11^.

These observations raise the possibility that the developmental cellular origin may contribute to functional heterogeneity in cell populations, such as in macrophages, during skeletal repair. Yolk sac-derived cells have been implicated in angiogenesis, vascularization, morphogenesis, and tissue remodeling, and can display immunophenotypic features distinct from cells derived from later hematopoietic waves of development ^12,13,14^. Developmental origin may therefore impart durable transcriptional, epigenetic, and functional specialization that persists into adulthood. Despite this, the broader cellular composition, transcriptional differences, and potential functions of embryonically derived populations during fracture repair remain poorly defined, particularly at a single-cell resolution.

Cx3-chemokine receptor 1 (Cx3cr1) is a marker for temporally restricted lineage tracing of embryonic myeloid populations. Following pulse labeling at E9.5 and using an inducible *Cx3cr1*^CreER/+^;*R26*^LSL − tdTomato/+^ reporter system with fate-mapping, embryonically labeled cells were shown to persist into adulthood, and tdTomato+ descendants were detected within femoral drill-hole defects, including within the osteoclast lineage, with tdTomato+ TRAP+ osteoclasts increasing during repair ^15,16^. These studies focused primarily on osteoclast differentiation within a focal bone-defect model rather than the broader tdTomato+ lineage response during fracture healing. Fortunately, Cx3cr1 expression is not restricted exclusively to the myeloid lineage. Cx3cr1-expressing populations have also been reported among dendritic cells, lymphocytes, endothelial cells, and hematopoietic stem and progenitor populations, raising the possibility that embryonic labeling using the Cx3cr1 promoter may capture a broader spectrum of adult cell states than previously appreciated ^17,18,19^. We therefore used the same embryonic lineage-tracing strategy in a closed tibial fracture model to characterize the persistence, distribution, and potential contribution of non-osteoclast Cx3cr1-lineage descendants during adult bone repair.

Here we combined embryonic pulse-labeling with single-cell transcriptomics and diphtheria toxin-mediated lineage depletion to determine how yolk sac-derived Cx3cr1 embryonically labeled cells contribute to the cellular environment during fracture repair. We characterized the persistence and distribution of lineage-labeled cells in adult tissues and within the healing callus, then tested the functional consequences of lineage depletion on callus formation and the cellular repair environment. Using single-cell analysis, transcriptional identities and predicted communication networks were identified in various cell populations. These studies reveal an unexpectedly heterogeneous yolk sac/Cx3cr1 -derived population spanning hematopoietic, vascular, and osteochondral compartments, and identify ontogeny as an important contributor to cellular heterogeneity during skeletal repair.

## RESULTS

### Yolk sac–derived Cx3cr1-lineage cells are enriched in the fracture site

To investigate embryonically labeled Cx3cr1-lineage cells during fracture repair, we generated two related mouse models. Pregnant dams were administered 4-hydroxytamoxifen (4OHT) at embryonic day 9.5 (E9.5) to induce Cre-mediated recombination in embryonic Cx3cr1-expressing cells. *Cx3cr1*^CreER/+^; *R26*^LSL − DTR/+^ offspring were used for functional depletion studies, enabling diphtheria toxin-mediated ablation via diphtheria toxin receptor (DTR) expression (Figure 1a). A second, trans-heterozygous model carrying both the tdTomato reporter and DTR alleles (*Cx3cr1*^CreER/+^; *R26*^LSL–tdTomato/LSL– DTR^) was used for lineage visualization, reporter-based depletion assessment, and single-cell transcriptomic analyses (Figure 1b). In these mice, E9.5 CreER activation enabled permanent tdTomato reporter expression as well as DTR-mediated sensitivity to diphtheria toxin following successful recombination of the respective alleles.

**Figure 1.**
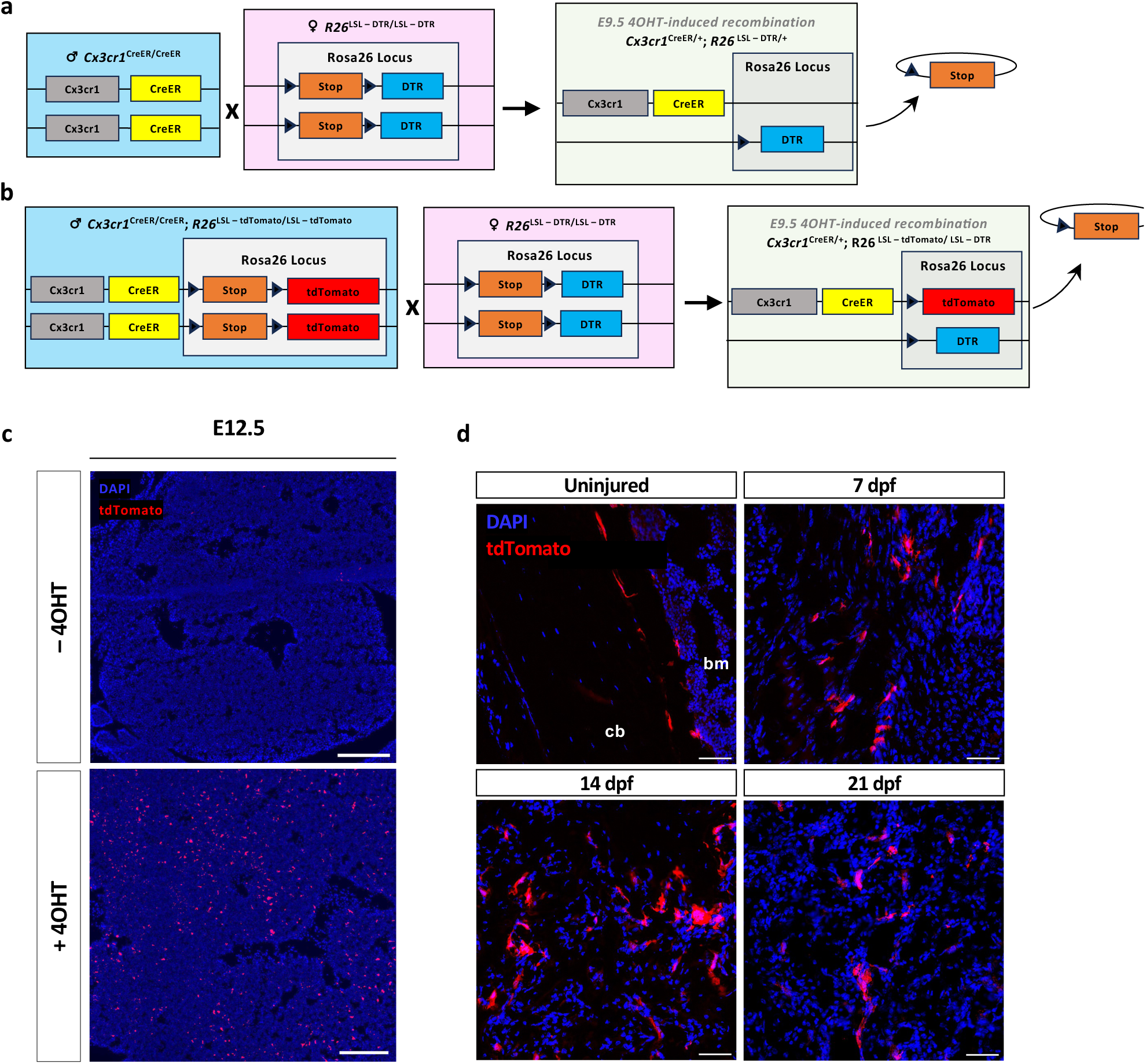
Embryonically labeled Cx3cr1-lineage cells persist into adulthood and accumulate within the healing fracture callus. **a,b** Breeding strategy used to generate *Cx3cr1*^CreER/+^;*R26*^LSL-DTR/+^ and *Cx3cr1*^CreER/+^;*R26*^LSL-tdTomato/LSL-DTR^ offspring. Embryonic Cx3cr1-lineage labeling was induced by administration of 4-hydroxytamoxifen (4OHT) at E9.5, resulting in permanent tdTomato labeling and DTR expression in recombined cells and their descendants. **c.** Representative fluorescence images of E12.5 embryos following maternal administration of saline (−4OHT) or 4-hydroxytamoxifen (+4OHT) at E9.5. DAPI (blue) labels nuclei, and tdTomato fluorescence is shown in red. Scale bars, 200 µm. **d.** Representative fluorescence images of endogenous tdTomato+ lineage-labeled cells in fracture callus at 7, 14, and 21 days post fracture (dpf), as well as a non-fractured tibia (No Fx) in an anatomically similar region. Nuclei were stained with DAPI mounting media; Scale bar, 50µm.

To verify 4OHT-dependent reporter induction, tdTomato expression was compared in embryos exposed to 4OHT or saline during development. Embryos were collected at E12.5 to evaluate reporter expression in descendants of cells labeled during the E9.5 induction window. Minimal tdTomato signal was detected in the absence of 4OHT, whereas robust reporter labeling was observed following E9.5 4OHT administration (Figure 1c). These findings confirmed successful induction of the tdTomato reporter during embryonic development.

To determine the potential yolk sac-derived cell localization within the fracture callus, we next examined the temporal distribution of tdTomato+ lineage cells over the course of fracture repair in young mice. Relative to uninjured tibiae, tdTomato+ cells accumulated and are maintained within the fracture callus spanning 7 to 21 days post-fracture (dpf), with 14 dpf injury sites exhibiting the greatest relative number of cells in the callus (Figure 1d). Particularly, at 14 and 21 dpf, tdTomato+ cells frequently appeared in discrete clusters within the callus rather than being uniformly distributed throughout the injury site. These clusters were particularly evident adjacent to cortical bone and within regions of the bridging callus, whereas comparatively few tdTomato+ cells were observed within the intramedullary space. In contrast, the uninjured tibial diaphysis exhibited minimal tdTomato labeling, suggesting that the embryonically labeled Cx3cr1-lineage population may be relatively scarce within uninjured bone but become enriched within the fracture environment following injury, prompting us to investigate whether extra-skeletal tissues serve as reservoirs for this niche.

### Embryonically labeled lineage exhibit widespread persistence across anatomically distinct tissues into advanced age

Previous splenectomy and parabiosis studies from our laboratory suggested that circulating yolk sac-derived Cx3cr1-lineage descendants can be recruited to sites of bone injury and that the spleen influences this response, as splenectomy was found to reduce the abundance of tdTomato+ cells within the fracture callus^15^. However, embryonically derived Cx3cr1-lineage cells have also been identified in other adult tissues, raising the possibility that multiple peripheral reservoirs may contribute to the injury response ^20^.

To determine if additional reservoirs persist in the adult mouse, we examined the distribution of embryonically labeled Cx3cr1-lineage cells across multiple tissues under homeostatic conditions. tdTomato+ cells were readily detected in the kidney, lung, small intestine, colon, testis, and heart in uninjured adult mice, demonstrating widespread persistence of the embryonically labeled lineage across anatomically and functionally distinct tissues (Figure S1a). Renal tdTomato+ cells were found to be evenly distributed within cortical interstitium, occurring predominantly as isolated cells, yet largely excluded from the annulated and densely nucleated glomeruli as well as epithelium-rich regions. Pulmonary tdTomato+ cells localized near vessels, likely representing alveolar yolk sac-derived macrophages which have been previously identified ^21^. tdTomato+ cells residing in the small intestine show distinct puncta within the villus lamina propria, while the labeled cells in the colon present a sparser distribution among the colonic mucosa, and regions surrounding the colonic crypts. tdTomato+ cells within the testis primarily reside on the periphery of the seminiferous tubules, and in the heart, labeled cells show less discriminant localization patterns and were relatively evenly distributed among the parenchyma.

Additionally, to determine whether these embryonically labeled populations persist with advancing age, we evaluated tissues in young (4-6 months old) and old (24-26 months old) unfractured mice, noting a pronounced increase in tdTomato+ cell abundance and architecture. As an example, the liver exhibited not only an increase in tdTomato+ cells with age but also presented an increase in reticular networks (Figure S1b). Because the aged cohort was not sufficiently powered for quantitative comparison, these observations are interpreted as evidence of long-term persistence and longevity.

Thus, embryonically labeled Cx3cr1-lineage cells are broadly distributed across peripheral tissue residences, supporting the notion that multiple persistent tissue reservoirs could contribute to the systemic response to skeletal injury.

### Yolk sac-derived labeled cells can be efficiently targeted for cell ablation

To determine the functional contribution of embryonically labeled Cx3cr1-lineage cells to fracture repair, we used the Cre-inducible DTR model described previously to selectively target this population following diphtheria toxin (DTx) administration. To assess the feasibility of targeting the embryonically labeled population in our *Cx3cr1*^CreER/+^;*R26*^LSL–tdTomato/LSL–DTR^ mouse model, immunofluorescence imaging was used to evaluate and visualize tdTomato+ cells within the fracture callus prior to and following diphtheria toxin administration. Representative images demonstrated reduced tdTomato fluorescence in DTx-treated calluses compared with saline-treated controls at 14 dpf, although reporter signal varied between animals (Figure S2a).

To further substantiate the efficacy of our depletion model – particularly in our functional *Cx3cr1*^CreER/+^;*R26*^LSL–DTR/+^ mice that lack a fluorescent reporter – we performed immunofluorescent staining using an anti-human heparin-binding EGF-like growth factor (HB-EGF) antibody. In our transgenic mouse line, Cre-mediated excision drives the expression of simian *HB-EGF*, which functions as the diphtheria toxin receptor (DTR) and confers susceptibility to diphtheria toxin (DTx)-mediated cell ablation. Although mice endogenously express murine *Hbegf*, species-specific amino acid differences within its EGF-like domain result in a negligible binding affinity for DTx, rendering wild-type mouse cells naturally resistant to the toxin ^22^.

Because human and simian HB-EGF share high sequence homology, the anti-human HB-EGF antibody reliably cross-reacts with the simian transgene without detecting endogenous murine *Hbegf*, providing a specific marker for DTR-expressing target cells, resulting in an average of at least 90% cell ablation (Figure S2b).

### Depletion of Cx3cr1-lineage cells alters callus composition at 14 dpf *in vivo*

We next sought to determine whether depletion of Cx3cr1-lineage cells altered the phenotype or structural progression of fracture healing *in vivo*. We focused on 14 and 21 dpf, as this interval spans active callus ossification, remodeling, and encompasses the time points at which tdTomato+ cells were most abundant within the callus (Table S1 a, b). Unadjusted comparisons between control and depleted animals at each time point were performed using unpaired t-tests with Welch’s correction.

At 14 dpf, depleted mice exhibited a lower callus fraction (CV/TV; mean difference [Depleted – Control] = −0.02152, 95% CI: −0.0429 to −0.0002, p = 0.048), but a higher bone fraction (BV/TV; mean difference = 0.1872, 95% CI: 0.0530 to 0.3214, p = 0.009) and bone mineral density (BMD; mean difference = 0.1350, 95% CI: 0.0327 to 0.2373, p = 0.012) compared to controls (Figure 2 a-d). Additionally, absolute total volume (TV; mean difference = -1.010, 95% CI: - 1.710 to -0.3098, p = 0.0071) and absolute callus volume (CV; mean difference = -0.9479, 95% CI: -1.680 to -0.2156, p = 0.0138) were also found to be significantly decreased in the depleted mice compared to controls (Figure S3 a, b). Histomorphometry, further supported these results, with the depleted mice exhibiting a greater woven bone fraction (mean difference = 10.23, 95% CI: 1.256 to 19.20, p = 0.03) compared to controls (Figure 2e). However, no significant differences were observed in tissue mineral density, bone volume, callus density, and polar moment of inertia (Figure S3 c-f).

**Figure 2.**
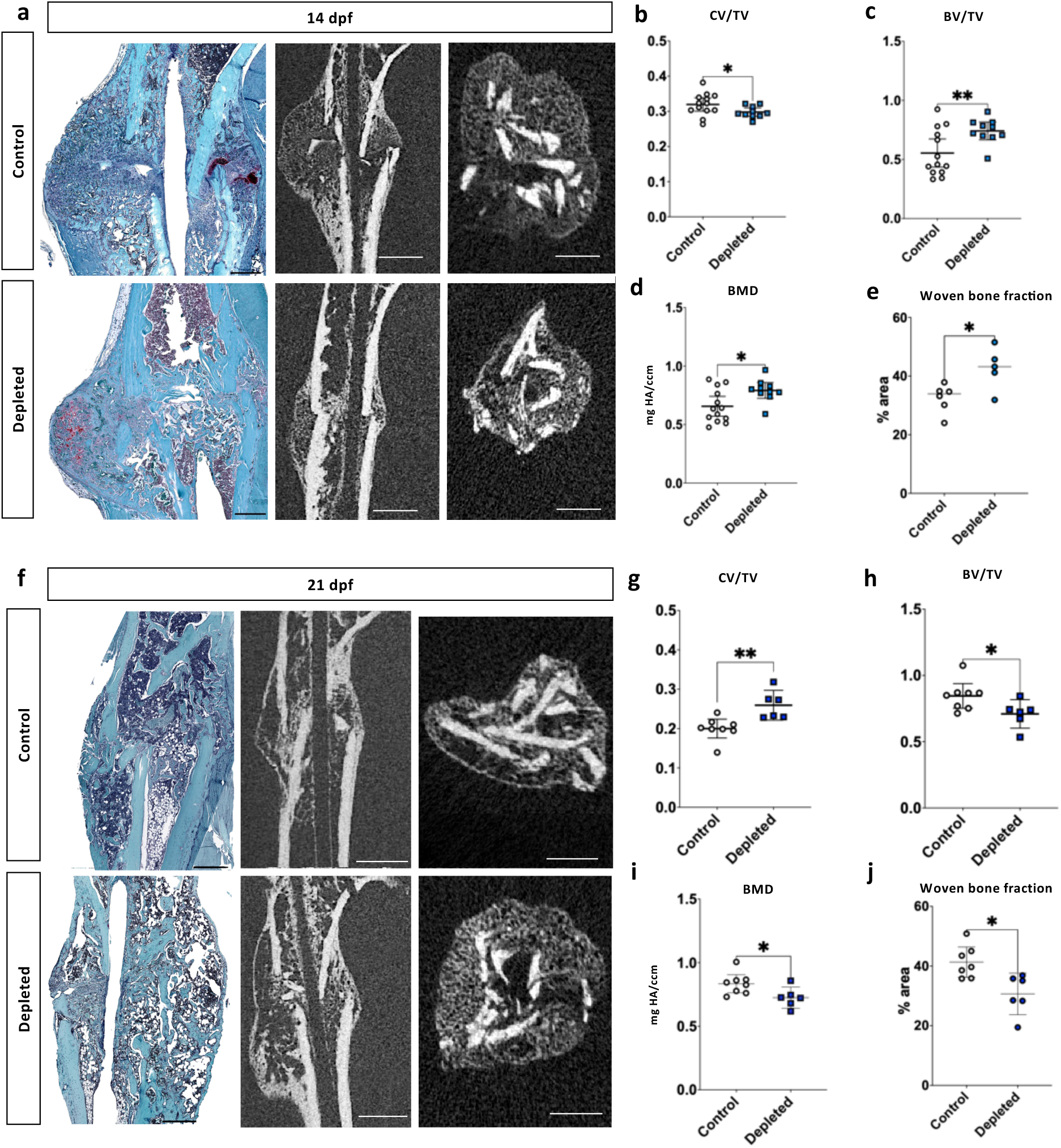
Cx3cr1-lineage cell depletion alters callus composition and impairs the temporal progression of fracture repair *in vivo.* **a.** Representative images and reconstructions of tibial fractures for control mice (top panel) and depleted mice (bottom panel) 14 dpf. From left to right images represent Safranin O/Fast Green stain, micro-CT radiography, and cross-sectional radiographic images at fracture plane. **b–d.** Quantitative analyses of callus fraction (CV/TV), bone fraction (BV/TV), and bone mineral density (BMD) at 14 dpf. **e.** Histomorphometric analysis of the 14 dpf callus woven bone fraction. For microCT analyses control n=13, depleted n= 10. For histology control n=6, depleted n=5. **f.** Representative images and reconstructions of tibial fractures for control mice (top panel) and depleted mice (bottom panel) 21 dpf. From left to right images represent Safranin O/Fast Green stain, micro-CT radiography, and cross-sectional radiographic images at fracture plane. **g–i.** Quantitative analyses of callus fraction (CV/TV), bone fraction (BV/TV), and bone mineral density (BMD) at 21 dpf. **j.** Histomorphometric analysis of the 21 dpf callus woven bone fraction. For microCT analyses control n=8, depleted n=6. For histology control n=7, depleted n=6. All microCT data are normalized to contralateral limb. Statistical test used for microct and histology at both time points was an unpaired t test with Welch’s correction and plots display mean with 95 CI. Individual points represent biological replicates. ns = p ≥ 0.05; * = p ≤ 0.05; ** = p ≤ 0.01. Safranin O/Fast Green scale bar, 500 µm, microCT radiographic image scale bars, 1.0 mm.

Thus, at 14 dpf, depletion produced a callus that was proportionally smaller but contained a greater fraction of mineralized bone. The accompanying increase in woven bone fraction supported the microCT findings, whereas unchanged TMD suggested that the density of the mineralized tissue itself was not altered at this stage.

Complementary multivariable regression analyses adjusting for sex, age at fracture, and fracture distance from the proximal growth plate identified significant associations between depletion and reduced total volume (p = 0.0261), increased bone fraction (p = 0.0400), and increased bone mineral density (p = 0.0426; Table S2). Together, these findings indicate that depletion altered early callus composition, resulting in a prematurely mineralized, dense and compact callus.

### Depletion produces an opposing phenotype at 21 dpf *in vivo*

By 21 dpf, however, this phenotype had reversed. Depleted mice exhibited a greater callus fraction (CV/TV; mean difference = 0.05934, 95% CI: 0.01924 to 0.09944, p = 0.008), yet a lower bone fraction (BV/TV; mean difference = -0.1356, 95% CI: -0.2613 to -0.01003, p = 0.037) and BMD (mean difference = -0.1089, 95% CI: -0.2059 to -0.01192, p = 0.031) compared to controls (Figure 2 f – i). We also found that absolute total volume (TV; mean difference = 0.7081, 95% CI: 0.2053 to 1.211, p = 0.0102), and callus volume (CV; mean difference = 1.216, 95% CI: 0.3865 to 2.046, p = 0.0105) were significantly increased in depleted mice, yet tissue mineral density (TMD; mean difference = -0.03516, 95% CI: -0.05354 to -0.01677, p = 0.0017) was significantly decreased (Figure S3 g-i). However, no significant differences were observed in bone volume, callus density, and pMOI at 21 dpf (Figure S3 j-l).

These findings indicate that by 21 dpf, compared to control, the depleted callus remained proportionally larger while containing less mineralized bone and mineralized tissue of lower density. This temporal reversal suggests that Cx3cr1-lineage depletion altered the normal progression of callus maturation rather than producing a static difference in callus morphology. Consistent with the microCT phenotype, histomorphometric analysis at 21 dpf also demonstrated a significantly lower woven bone fraction in depleted mice compared to controls (mean difference = −10.65 percentage points, 95% CI: −18.27 to −3.04, p = 0.01) supporting impaired bone formation and progression toward a mature, and mineralized callus (Figure. 2j).

### Cx3cr1-lineage depletion disrupts the normal temporal progression of repair in vivo

We next directly analyzed changes in microCT parameters between 14 and 21 dpf, and found that CV/TV decreased from 14 dpf to 21 dpf for both conditions, but the magnitude of this reduction differed significantly by condition (time × condition interaction: F(1,33) = 17.29, p = 0.0002; interaction effect size = -0.08086, 95% CI: -0.1204 to -0.04130), with a greater decrease in control than in depleted mice (Figure S3 m). BV/TV similarly exhibited a significant time × condition interaction (F(1,33) = 10.39, p = 0.0029; interaction effect size = 0.3228, 95% CI: 0.1190 to 0.5267). Specifically, control calluses exhibited a significant increase in BV/TV between 14 and 21 dpf (Šídák-adjusted p = 0.0002), whereas depleted calluses showed no statistically significant change over the same interval (Šídák-adjusted p = 0.8965; Figure S3 n). BMD followed a similar pattern, increasing significantly between 14 and 21 dpf in control mice (Šídák-adjusted p = 0.0022), whereas no significant temporal change was observed following depletion (Šídák-adjusted p = 0.1519), resulting in a significant time × condition interaction (F(1,33) = 10.48, p = 0.0028; interaction effect size = 0.2439, 95% CI: 0.09059 to 0.3972).

Together, these findings demonstrate that embryonically derived Cx3cr1-lineage cell depletion alters not only callus composition at individual stages of repair, but also the trajectory of healing between 14 and 21 dpf. Control calluses underwent the expected reduction in relative callus size and accompanying increase in bone fraction and mineral density, whereas these changes were absent or attenuated following depletion. These data are therefore consistent with impaired progression of callus maturation and remodeling following Cx3cr1-lineage cell depletion.

### Single-cell transcriptomic profiling at 14 dpf reveals that Cx3cr1-lineage cells are heterogeneous

To transcriptionally characterize the role of Cx3cr1-lineage-labeled cells in fracture healing, we performed single-cell RNA sequencing (scRNA-seq) on cells isolated from the adult mouse fracture callus, with the goal of defining the cellular composition, transcriptional heterogeneity, and predicted communication networks associated with this lineage. As previously described, adult mice were embryonically labeled with tdTomato following administration of 4OHT to dams at E9.5, allowing lineage-labeled cells to be identified at single-cell resolution. The mice then underwent stabilized transverse tibial fractures, and fracture calluses were collected 14 dpf. For single-cell isolation, tissue was collected within 1 mm proximal and distal to the fracture plane, and skin and muscle were removed.

Following quality-control filtering, the complete dataset consisted of 60,274 cells from three control and two depleted biological replicates (Figure S4 a-c). Because the overall goals of this experiment were to both characterize the endogenous tdTomato+ population and subsequently determine the consequences of its depletion, we used *Cx3cr1*^CreER/+^; *R26*^LSL–tdTomato/LSL– DTR^ mice. However, to first characterize the lineage within an unperturbed fracture-healing environment, the initial analyses described here were restricted to the three control samples. Initial unsupervised clustering at a resolution of 0.2 identified 17 transcriptionally distinct clusters, which were annotated using established lineage-specific marker genes (Figure. 3a; Figure S4 d). Subsequent reclustering of tdTomato+ cells revealed a discrete endothelial population that had initially been grouped within the osteochondral progenitor cluster. We therefore performed a retrospective marker-based extraction of endothelial cells from the full dataset, resulting in 18 final annotated cell populations used for downstream analyses (Figure S4 e, f).

**Figure 3.**
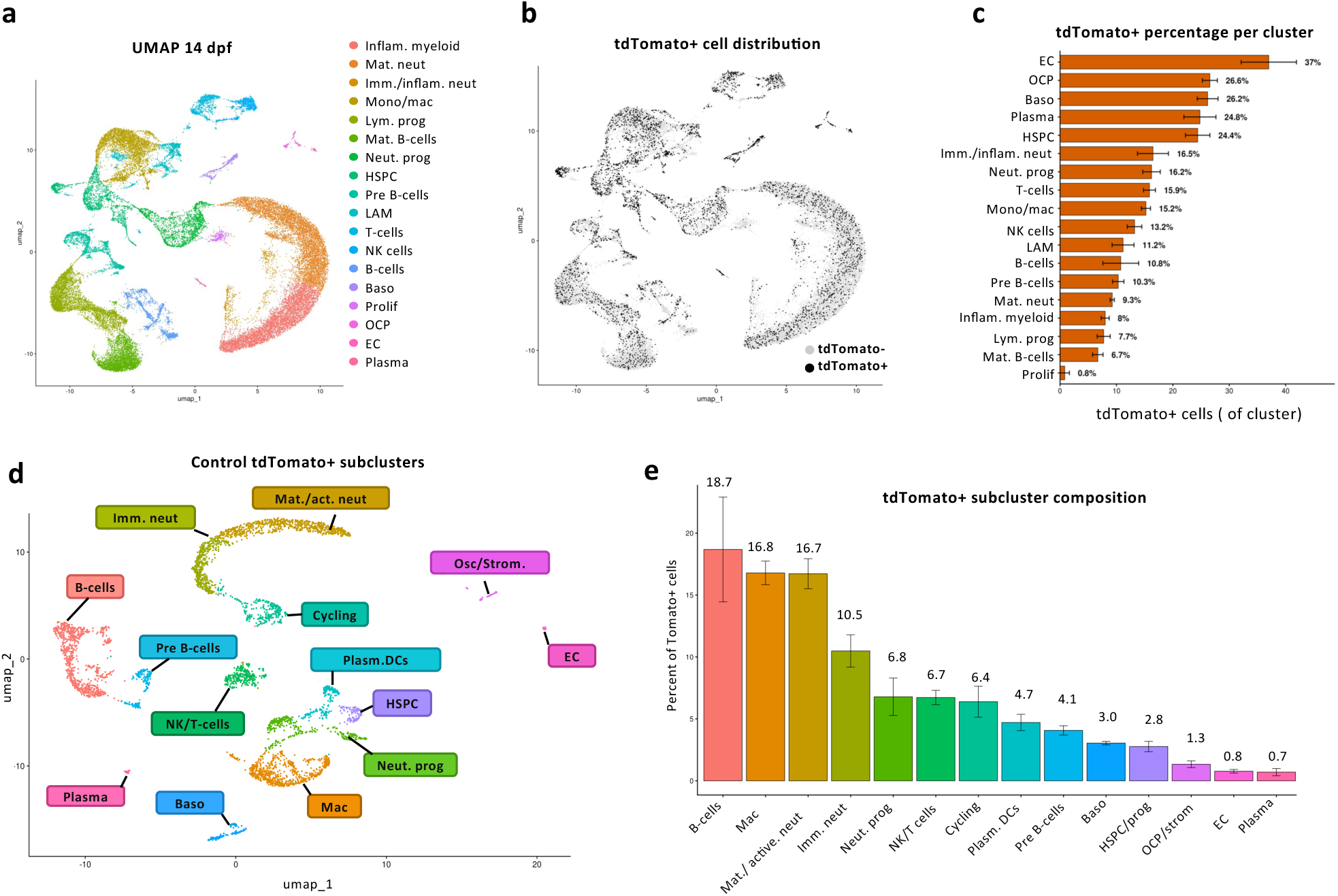
Single-cell profiling reveals broad cellular heterogeneity within the Cx3cr1-lineage-labeled compartment. **a.** Uniform Manifold Approximation and Projection (UMAP) of 40,296 cells isolated from 14 dpf fracture calluses from three control mice (*Cx3cr1^CreER/+^*; *R26^LSL – tdTomato/LSL – DTR^).* Each point represents an individual cell, with cells positioned according to similarity in their transcriptomic profiles and colored according to the final annotated cell population. Eighteen cell populations were ultimately and annotated. **b.** UMAP of cells isolated from 14 dpf control fracture calluses, colored according to tdTomato transcript detection status. Each point represents an individual cell; tdTomato+ cells were defined by detectable tdTomato transcript expression (black), whereas tdTomato− cells lacked detectable reporter transcript (gray). **c.** Percentage of cells with detectable tdTomato transcript within each annotated cell population. Bars represent the mean percentage of tdTomato+ cells within each cluster across the three control biological replicates, with error bars indicating ± SEM across mice. Because tdTomato status was assigned by transcript detection, these values reflect the frequency of detectable reporter expression and may underestimate the true frequency of lineage-labeled cells. **d.** UMAP of tdTomato+ cells isolated from control fracture calluses and re-clustered independently, revealing 14 transcriptionally defined subpopulations. Each point represents an individual cell, and colors indicate the assigned subcluster identity. **e.** Relative composition of the tdTomato+ compartment across the identified subclusters. Bars represent the mean percentage of transcript-detected tdTomato+ cells assigned to each population across the three control biological replicates, with error bars indicating ± SEM. **Abbreviations:** Inflam. myeloid, inflammatory myeloid cells; Mat. neut, mature neutrophils; Imm./inflam. neut, immature/inflammatory neutrophils; Mono/mac, monocytes/macrophages; Lym. prog, lymphoid progenitors; Mat. B-cells, mature B cells; Neut. prog, neutrophil progenitors; HSPC, hematopoietic stem/progenitor cells; LAM, lipid-associated macrophages; Baso, basophils; Prolif, proliferating cells; OCP, osteochondral progenitors; EC, endothelial cells; Mac, macrophages; Mat./active. neut, mature/activated neutrophils; Imm. neut, immature neutrophils; Plasm. DCs, Plasmacytoid dendritic cells, OCP/strom, osteochondral progenitor/stromal cells.

To specifically identify tdTomato+ lineage-labeled cells within the control fracture calluses, we incorporated the tdTomato-WPRE sequence into the transcriptomic reference. Cells with detectable tdTomato transcript expression (≥1 UMI) were operationally classified as tdTomato+, consistent with reporter expression following Cre-mediated recombination. However, because ambient tdTomato RNA could potentially result in spurious classification of tdTomato− cells as positive, each library was additionally evaluated using SoupX. Estimated ambient RNA contamination fractions (ρ) were low across all libraries, and contamination correction did not alter tdTomato classification for any cells, indicating that ambient tdTomato transcripts were unlikely to meaningfully inflate the identified tdTomato+ population (Table S3). Conversely, because single-cell RNA sequencing is subject to stochastic transcript capture and dropout, several lineage-labeled cells may have lacked detectable tdTomato transcripts and therefore been classified as tdTomato−. Thus, transcript-based classification likely provides a conservative estimate of the tdTomato+ population.

Across the three control mice, 35,724 cells were classified as tdTomato− and 4,572 as tdTomato+, representing approximately 11% of the analyzed cells. Visualization of tdTomato status across the UMAP demonstrated that lineage-labeled cells were broadly distributed across cell populations rather than confined to a single cluster (Figure 3b). Unexpectedly, endothelial cells contained the greatest proportion of tdTomato+ cells, with approximately 37% of cells within this population classified as positive (Figure 3c). Osteochondral progenitors, basophils, plasma cells, and hematopoietic stem/progenitor cells (HSPCs) similarly contained substantial tdTomato+ fractions of 26.6%, 26.2%, 24.8%, and 24.4%, respectively.

To better characterize the cellular identities represented within the Cx3cr1-lineage-labeled population, we next subset and re-clustered all tdTomato+ cells from the control mice. Reclustering identified 14 distinct transcriptional states spanning myeloid populations, including macrophages, neutrophils, and basophils; lymphoid populations, including B cells, pre-B cells, and NK/T cells; stromal/osteochondral cells; and endothelial cells (Figure 3d; Figure S5a). Thus, Cx3cr1-lineage labeling was retained across a remarkably heterogeneous collection of cell states within the healing fracture callus 14 dpf. Evaluation of the tdTomato+ compartment further showed that B cells, macrophages, and neutrophils represented particularly large fractions of lineage-labeled cells, accounting for 18.7%, 16.8%, and 16.7% of the tdTomato+ population, respectively (Figure 3e).

To further validate the identities of the three smallest tdTomato+ subclusters — plasma cells, endothelial cells, and osteochondral progenitor/stromal cells — we examined expression of canonical lineage-associated markers across all tdTomato+ subclusters. Each population displayed a distinct marker profile consistent with its assigned identity, with minimal expression of these defining markers in unrelated clusters (Figure S5b).The osteochondral/stromal cluster strongly expressed a broad matrix/stromal program, including collagens and genes such as *Dcn, Lum, and Bgn*. The endothelial cluster showed strong expression of discrete endothelial markers including *Cdh5, Kdr, Ptprb, Clec14a, Emcn, Tek*, and *Egfl7*. The plasma cell cluster strongly expressed specific plasma-cell-associated genes including *Jchain, Mzb1, Sdc1*, and *Xbp1*. We additionally compared tdTomato transcript expression across subclusters and observed that all clusters contained notable reporter expression (Figure S5c). Specifically, tdTomato expression varied across cell populations, demonstrating heterogeneous reporter transcript abundance. The smaller osteochondral progenitor/stromal, endothelial, and plasma-cell populations did not exhibit uniquely elevated tdTomato expression relative to the other tdTomato+ subclusters, arguing against unusually high reporter abundance as an explanation for their identification. Cell-cycle scoring further characterized proliferative activity across the tdTomato+ compartment, revealing distinct S- and G2/M-phase signatures among several progenitor and cycling populations (Figure S5d). We also examined the tdTomato+ subcluster composition within each of the three control mice. Although the relative abundance of individual populations varied among mice, major hematopoietic and stromal populations were represented across biological replicates, indicating that the observed heterogeneity of the tdTomato+ compartment was not driven exclusively by a single mouse (Figure S5e, Table S4).

### tdTomato+ Cx3cr1-lineage identity is associated with distinct progenitor transcriptional states

Given the broad distribution of tdTomato+ Cx3cr1-lineage-labeled cells across the fracture callus, we next asked whether individual cell populations were differentially represented within the tdTomato+ and tdTomato− compartments. Using Propeller analysis to compare paired tdTomato+ and tdTomato− cell-type proportions across the three control mice, we identified multiple populations with significant compositional differences that remained significant following false discovery rate (FDR) correction (Figure S6a; Table S5).

Notably, several progenitor populations showed greater relative representation among cells with detectable tdTomato transcript. Osteochondral progenitors represented a mean of 1.34% of tdTomato+ cells compared with 0.47% of tdTomato− cells (P = 1.25 × 10⁻⁶, FDR = 1.61 × 10⁻⁵); HSPCs represented 11.7% of tdTomato+ cells versus 4.75% of tdTomato− cells (P = 2.68 × 10⁻⁶, FDR = 1.61 × 10⁻⁵); and neutrophil progenitors represented 8.0% of tdTomato− cells versus 5.3% of tdTomato+ cells (P = 2.7 × 10⁻³, FDR = 4.9 × 10⁻³). Several additional populations also differed significantly in their relative representation according to tdTomato transcript status following FDR correction, including basophils (FDR = 1.61 × 10⁻⁵), plasma cells (FDR = 2.48 × 10⁻⁵), endothelial cells (FDR = 3.32 × 10⁻⁵), mature B-cells (FDR = 2.51 × 10⁻⁴), lymphoid progenitors (FDR = 0.0025), inflammatory myeloid cells (FDR = 0.0025), T-cells (FDR = 0.0045), immature/inflammatory neutrophils (FDR = 0.0059), monocytes/macrophages (FDR = 0.0059), and mature neutrophils (FDR = 0.0224). In contrast, proliferating cells, NK cells, pre-B cells, B-cells, and lipid-associated macrophages showed no significant difference in relative representation.

Together, these findings indicate that detectable tdTomato expression was non-randomly distributed across various transcriptionally defined cell states, with several progenitor populations represented at greater relative frequencies within the tdTomato+ compartment. However, because tdTomato status was defined by transcript detection, the tdTomato− compartment may include lineage-labeled cells in which reporter transcript was not captured. Therefore, these comparisons reflect relative representation according to detectable tdTomato expression rather than absolute lineage identity.

To determine if tdTomato status was associated with transcriptional differences within individual cell types, paired pseudobulk differential expression analysis comparing tdTomato+ and tdTomato− cells was undertaken. This analysis identified at least one significantly differentially expressed gene in 14 of the 17 populations evaluated (Figure S6b). No significant tdTomato-associated genes were detected in inflammatory myeloid cells, lymphoid progenitors, or endothelial cells under the applied significance criteria, indicating that we could not detect robust tdTomato-associated transcriptional differences within these populations. Proliferating cells were excluded from this analysis because two of the three control animals contained no tdTomato+ cells within this population.

The magnitude of transcriptional differences associated with detectable tdTomato expression varied substantially across cell types. Neutrophil progenitors exhibited the greatest number of differentially expressed genes, with 154 genes significantly higher in tdTomato+ cells and 188 higher in tdTomato− cells. HSPCs exhibited the second largest difference, with 36 genes higher in tdTomato+ cells and 59 higher in tdTomato− cells. Osteochondral progenitors also exhibited a distinct, although smaller, set of tdTomato-associated transcriptional differences. Together, these findings demonstrate that transcriptional differences associated with tdTomato detection were particularly pronounced within select progenitor populations. Therefore, we next examined neutrophil progenitors, HSPCs, and osteochondral progenitors in greater detail.

Within neutrophil progenitors, tdTomato− cells showed greater expression of genes including *Olfm4, Ltf, Ngp,* and *Cd177*, consistent with expression profiles associated with neutrophil differentiation (Figure 4a). In contrast, tdTomato+ neutrophil progenitors showed increased expression of several ribosomal transcripts together with *Plac8, Elane,* and *Prtn3*. The coordinated elevation of *Elane* and *Prtn3*, which encode primary granule-associated proteins expressed during early granulopoiesis, suggests that tdTomato+ neutrophil progenitors occupy a transcriptionally distinct granulocytic maturation state relative to their tdTomato− counterparts. A similarly distinct transcriptional pattern was observed within HSPCs (Figure 4b). tdTomato− HSPCs showed increased expression of genes including *Olfm4, Cxcl10, Fn1, Car2, Hemgn,* and *Blvrb*, whereas tdTomato+ HSPCs exhibited increased expression of genes including *Satb1, Meis1, Cd69,* and *Basp1*. Rather than representing entirely distinct cell identities, these differences suggest that tdTomato+ and tdTomato− HSPCs occupy different transcriptional states within the same broadly annotated progenitor compartment.

**Figure 4.**
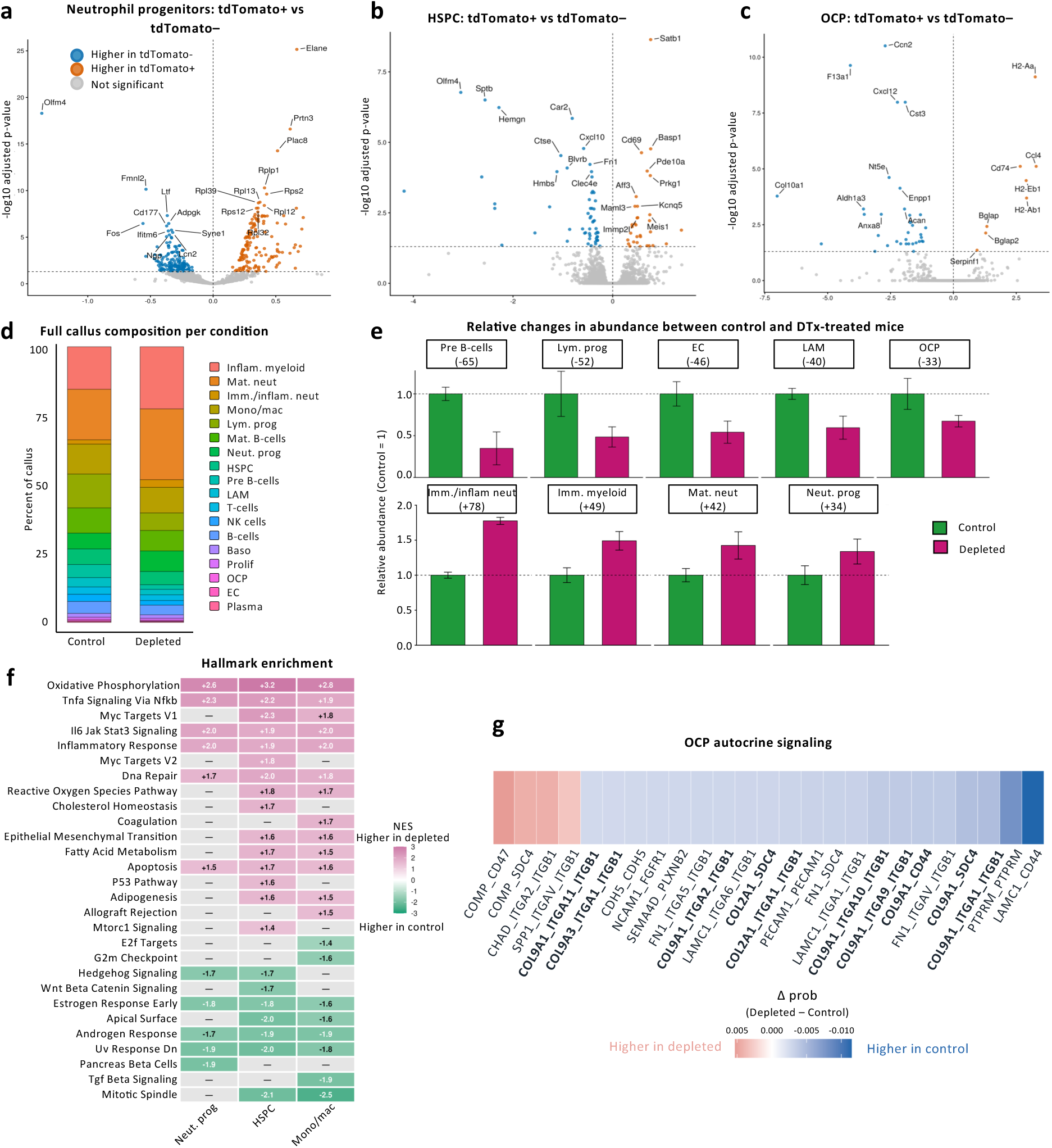
Cx3cr1-lineage identity is associated with distinct progenitor transcriptional states and depletion remodels the fracture callus cellular environment. **a-c.** Pseudobulk differential expression analysis comparing detectable (tdTomato+) versus undetectable (tdTomato−) tdTomato transcript across the three control biological replicates in neutrophil progenitors, hematopoietic stem/progenitor cells (HSPC), and osteochondral progenitors (OCP) respectively. Raw counts were aggregated by mouse and tdTomato detection status, and differential expression was assessed using DESeq2 with comparisons paired by mouse. The volcano plot displays log2 fold change for tdTomato+ relative to tdTomato− cells on the x-axis and −log10 Benjamini–Hochberg-adjusted P value on the y-axis. Genes significantly higher in tdTomato+ cells are shown in orange, genes significantly higher in tdTomato− cells are shown in blue, and genes not reaching statistical significance are shown in gray. The horizontal dashed line indicates an adjusted P value of 0.05. **d.** Mean relative cell-type composition of control and Cx3cr1-lineage-depleted fracture calluses. For each annotated population, the percentage of recovered cells was calculated independently within each mouse and then averaged across biological replicates within each condition (Control, n = 3 mice; Depleted, n = 2 mice). Stacked bars therefore represent the mean proportional cellular composition of each condition. **e.** Propeller compositional analysis representation for selected cell populations between control and depleted 14 dpf fracture calluses using per-mouse cluster proportions. For each population, the mean control proportion was normalized to 1, and depleted values are shown relative to this reference. Values above 1 indicate greater relative representation in depleted calluses, whereas values below 1 indicate lower relative representation. Percentages shown above each comparison indicate the relative difference between the depleted and control group means. Error bars represent SEM across biological replicates. **f.** Gene Set Enrichment Analysis was performed using Hallmark gene sets comparing depleted and control fracture calluses. Heatmap values indicate normalized enrichment scores (NES). Positive NES values (pink) indicate pathways enriched in depleted samples, whereas negative NES values (green) indicate pathways enriched in control samples. Gray cells indicate pathways with Benjamini–Hochberg-adjusted P values ≥ 0.05. Multiple-testing correction was performed independently within each cell type across its Hallmark gene-set tests. **g.** Differential autocrine signaling among osteochondral progenitors; bold text highlights collagen-associated interactions pertinent to fracture repair. Color represents the difference in predicted communication probability between depleted and control samples, with red indicating stronger predicted communication in depleted calluses and blue indicating stronger predicted communication in controls.

Together, these analyses demonstrate that embryonically labeled Cx3cr1-lineage cells differ from their unlabeled counterparts not only in their distribution across the fracture callus, but also in their transcriptional state within selected cell populations. The strongest tdTomato-associated transcriptional differences occurred within hematopoietic and osteochondral progenitor populations, identifying these compartments as potential sites through which the labeled lineage may particularly influence fracture repair.

### Osteochondral progenitors exhibit distinct lineage-associated transcriptional programs and predicted communication networks

We next focused on osteochondral progenitors because of their direct relevance to cartilage and bone formation during fracture repair, and because of the high tdTomato+ representation, with approximately 27% of osteochondral progenitors classified as tdTomato+. Osteochondral progenitors were also significantly enriched within the tdTomato+ compartment relative to the tdTomato− compartment, and pseudobulk differential expression analysis identified 39 biological genes that were significantly differentially expressed between tdTomato+ and tdTomato− cells, with 8 genes higher in tdTomato+ cells and 31 higher in tdTomato− cells. The tdTomato gene was excluded from this analysis. Given their substantial lineage labeling, preferential representation within the tdTomato+ compartment, transcriptional divergence according to tdTomato status, and direct functional relevance to skeletal repair, we therefore examined the transcriptional programs and predicted intercellular communication characteristics of tdTomato+ and tdTomato− osteochondral progenitors in greater detail.

Among control mice, pseudobulk differential expression analysis identified transcriptional differences between tdTomato+ and tdTomato− osteochondral progenitors. tdTomato+ cells showed higher expression of several osteoblast- and matrix-associated genes, including *Bglap*, *Bglap2*, and *Serpinf1*, as well as *Cd74* and *Ccl4* (Fig. 4c, Table S6). In addition, tdTomato+ osteochondral progenitors exhibited higher expression of MHC class II-associated genes, including *H2-Aa*, *H2-Ab1*, and *H2-Eb1*, consistent with an immune-associated transcriptional program. In contrast, tdTomato− osteochondral progenitors showed higher expression of genes associated with cartilage differentiation and endochondral ossification, including *Ccn2*, *Col10a1*, and *Acan*. Together, these findings indicate substantial lineage-associated transcriptional heterogeneity within the osteochondral progenitor niche.

To assess whether these transcriptional differences reflected broader functional programs, we performed Gene Ontology Biological Process over-representation analysis on genes higher in tdTomato+ and tdTomato− osteochondral progenitors (Figure S7a). Genes higher in tdTomato− cells were enriched for extracellular matrix organization, cartilage development, ossification, and bone mineralization, whereas genes higher in tdTomato+ cells were enriched for immune-associated processes, including leukocyte cell-cell adhesion, lymphocyte and T-cell activation, and MHC class II-mediated antigen processing and presentation.

We also used CellChat to compare predicted intercellular communication involving tdTomato+ and tdTomato− osteochondral progenitors (Figure S7b, c; Table S7a, b). tdTomato+ osteochondral progenitors preferentially participated in outgoing predicted communication with immune and endothelial populations, including SEMA3 and ncWNT signaling toward endothelial cells and MIF and ANNEXIN signaling toward B-cells. They also received preferential predicted inputs from endothelial, neutrophil, macrophage, and inflammatory myeloid populations through pathways including COLLAGEN, THBS, FN1, SEMA4, and TNF. In contrast, tdTomato− osteochondral progenitors displayed particularly strong predicted bidirectional communication with proliferating cells, including outgoing COLLAGEN, FN1, SPP1, NCAM, THBS, and LAMININ signaling and incoming NCAM signaling. These findings suggest that tdTomato+ osteochondral progenitors occupy a distinct immune- and vascular-associated communication niche, whereas tdTomato− osteochondral progenitors are more strongly coupled to proliferative and extracellular matrix-associated programs.

Together, differential expression, functional enrichment, and inferred cell-cell communication analyses identify distinct transcriptional and signaling-associated states between tdTomato+ and tdTomato− osteochondral progenitors, supporting lineage-associated functional differences within the fracture callus.

### Single-cell profiling following Cx3cr1-lineage depletion suggests myeloid enrichment and reduced lymphoid transcriptional priming

With a more comprehensive understanding of the transcriptional differences between tdTomato+ Cx3cr1-lineage cells and their tdTomato− counterparts, we next evaluated how depletion of the labeled lineage altered the cellular landscape of the fracture callus 14 dpf. In parallel with saline-treated controls, mice in the depletion cohort received diphtheria toxin (DTx) to ablate DTR-expressing Cx3cr1-lineage cells. Single-cell profiling at 14 dpf revealed modest but coordinated differences in the relative representation of several immune populations between control and depleted mice (Figure 4d). Given the limited number of biological replicates in the depleted cohort (n=2), these compositional differences were interpreted primarily as descriptive trends.

To evaluate changes in cluster composition, we first performed Propeller analysis across control and depleted samples. No population remained significant following FDR correction, although nominal differences were detected for pre-B cells (P = 0.011) and immature/inflammatory neutrophils (P = 0.045) (Figure 4e; Table S8a). Despite the absence of FDR-significant differences, several myeloid populations showed greater relative representation in depleted calluses, including immature/inflammatory neutrophils (1.56% in control vs. 2.76% in depleted; +77.5%), inflammatory myeloid cells (15.1% vs. 22.5%; +49.1%), mature neutrophils (18.0% vs. 25.6%; +42.5%), and neutrophil progenitors (5.56% vs. 7.44%; +33.8%). Conversely, several lymphoid populations showed lower relative representation in depleted calluses, including pre-B cells (4.78% vs. 1.66%; −65.2%), lymphoid progenitors (13.1% vs. 6.32%; −51.5%), and NK cells (2.59% vs. 1.69%; −34.6%) (Table S8b). These relative changes were calculated from mean per-mouse cluster proportions, and examination of individual biological replicates showed generally consistent directional differences across mice (Table S9 a, b). Together, although these compositional differences did not withstand multiple-testing correction, their coordinated direction suggests that Cx3cr1-lineage depletion is associated with a relative shift in callus immune composition toward greater myeloid and reduced lymphoid representation.

To determine if this compositional shift was accompanied by corresponding changes in lineage-associated transcriptional programs within hematopoietic stem and progenitor cells (HSPCs), we used standardized per-mouse pseudobulk signature scores derived from literature-informed lymphoid and myeloid gene sets. To minimize ad hoc marker selection, we constructed the lymphoid- and myeloid-lineage signatures using representative lineage-affiliated genes described during early hematopoietic lineage priming (Ng et al. 2009) ^23^. In our analysis, positive scores entail that the mouse expressed the specific signature in question above the five-mouse average. Conversely, a negative score suggests expression lower than the average of the five mice. Although the scores cannot serve as an absolute measure to distinguish lymphoid vs myeloid characteristics, we found that depleted samples show a relative reduction in lymphoid-associated transcription and a modest shift toward myeloid-associated transcriptional priming compared with controls (Table S10). Although underpowered, these findings serve as an exploratory means of further understanding the relative enrichment of myeloid populations and reduction in lymphoid populations observed at the cluster-composition level during fracture repair.

Together, these results suggest that depletion of Cx3cr1-lineage cells is associated with coordinated remodeling of the hematopoietic compartment during fracture healing. In addition to altered representation of mature myeloid and lymphoid populations, HSPCs displayed a transcriptional pattern consistent with reduced lymphoid and relatively increased myeloid lineage priming, suggesting that the effects of Cx3cr1-lineage depletion may extend upstream to hematopoietic progenitor states.

### Cx3cr1-lineage depletion induces a coordinated inflammatory and stress-associated transcriptional program across multiple hematopoietic populations

We next focused on the cell populations exhibiting the greatest number of differentially expressed genes between control and depleted calluses to identify populations with the largest transcriptional differences following depletion (Figure S8a). Neutrophil progenitors exhibited the greatest differential-expression burden, with 27 genes significantly higher in depleted samples and 69 higher in controls. HSPCs exhibited 23 genes higher in depleted samples and 27 higher in controls, whereas monocytes/macrophages showed a greater number of genes elevated following depletion, with 25 genes higher in depleted samples compared with six in controls.

After identifying neutrophil progenitors, HSPCs, and monocytes/macrophages as the three populations with the greatest number of condition-associated transcriptional changes, we next sought to determine whether these populations exhibited coordinated changes in biological programs. Hallmark gene set enrichment analysis was performed using pseudobulk-ranked gene lists for each cell type, and significantly enriched pathways were compiled across neutrophil progenitors, HSPCs, and monocytes/macrophages (Figure 4f). Despite differences in their individual transcriptional responses, all three populations exhibited enrichment in depleted samples for oxidative phosphorylation, TNFα signaling via NF-κB, IL6–JAK–STAT3 signaling, inflammatory response, DNA repair, and apoptosis. Together, these pathways indicate a coordinated inflammatory and stress-associated transcriptional state following Cx3cr1-lineage depletion. In contrast, control samples showed more cell-type-specific enrichment of developmental and proliferative programs, including Hedgehog signaling in neutrophil progenitors and HSPCs, Wnt/β-catenin signaling in HSPCs, and E2F targets, G2M checkpoint, and mitotic spindle programs in selected populations. These findings suggest that depletion induces a shared inflammatory/stress-associated state across multiple hematopoietic populations, while control populations retain comparatively distinct lineage-associated and proliferative transcriptional programs.

To further examine the shared inflammatory response, we evaluated leading-edge genes contributing to TNFα signaling via NF-κB and inflammatory response enrichment (Figure S8 b). For TNFα signaling via NF-κB, 37 leading-edge genes were shared across neutrophil progenitors, HSPCs, and monocytes/macrophages, representing approximately 52%, 43%, and 50% of the respective leading-edge gene sets respectively. Similarly, 26 inflammatory-response leading-edge genes were shared across all three populations, representing approximately 51%, 38%, and 39% of the respective gene sets. Shared genes included canonical inflammatory and cytokine-associated mediators such as *Il1a, Il1b, Cxcl1, Cxcl2, Cxcl10, Ccrl2, Traf1,* and *Gadd45b*. Thus, the pathway enrichment observed following depletion was supported by substantial overlap in the genes contributing to these inflammatory programs across transcriptionally distinct hematopoietic populations.

To determine if this coordinated transcriptional response was accompanied by altered predicted intercellular communication, CellChat analysis was used to identified ligand–receptor interactions that were consistently altered across neutrophil progenitors, HSPCs, and monocytes/macrophages. Among predicted incoming interactions that were stronger following depletion, several involved FN1–CD44 or FN1–integrin signaling, frequently with lipid-associated macrophages as predicted signaling partners. Conversely, several collagen-associated interactions, including COL1A1–CD44 and COL1A2–CD44, were predicted to be stronger in controls (Figure S8 c). These findings suggest that depletion alters extracellular-matrix-associated communication within the hematopoietic niche, although the functional consequences of these predicted interactions remain to be determined.

Shared outgoing signaling was similarly remodeled following depletion. ANXA1–FPR1/FPR2 and TNF–TNFRSF1B interactions were predicted to be stronger in depleted samples, whereas LGALS9–CD44/CD45 and NAMPT–ITGA5/ITGB1 interactions were comparatively stronger in controls (Figure S8 d). Rather than indicating a uniformly pro-inflammatory signaling program, these changes suggest broad reorganization of innate immune and inflammatory-regulatory communication following Cx3cr1-lineage depletion.

Together, these analyses identify a coordinated condition-associated response across multiple hematopoietic populations characterized by enrichment of inflammatory transcriptional programs and altered predicted intercellular communication. In conjunction with the increased relative representation of neutrophilic and inflammatory myeloid populations following depletion, these findings are consistent with disruption of the normal inflammatory environment of the healing callus following loss of the embryonically labeled Cx3cr1 lineage.

### Cx3cr1-lineage depletion alters predicted collagen–integrin signaling in osteochondral progenitors

We further investigated osteochondral progenitors (OCPs), as tdTomato+ and tdTomato− OCPs exhibited distinct transcriptional profiles, raising the possibility that Cx3cr1-lineage depletion could alter signaling within a population directly involved in skeletal repair. CellChat analysis was therefore used to compare predicted autocrine communication within OCPs from control and depleted calluses. This analysis revealed coordinated differences in extracellular-matrix-associated signaling between conditions (Figure 4g). Specifically, several collagen–integrin ligand–receptor interactions, including COL9A1- and COL9A3-associated signaling through ITGA1, ITGA2, ITGA9, ITGA10, ITGA11, and ITGB1-containing receptor complexes, showed greater predicted interaction probabilities in control OCPs than in depleted OCPs. Similar reductions were observed for several COL1A1- and COL2A1-associated interactions.

Because collagen–integrin signaling contributes to cell–matrix adhesion and osteochondral differentiation, these findings suggest that depletion is associated with altered matrix-dependent signaling within the OCP compartment. Additionally, coordinated reduction in collagen-associated autocrine signaling is consistent with disruption of the normal osteochondral signaling environment following Cx3cr1-lineage depletion. Thus, CellChat analysis indicates that Cx3cr1-lineage depletion is associated with a broad reconstruction of predicted OCP communication, characterized by reduced collagen–integrin autocrine signaling and altered interactions with hematopoietic and immune populations, pointing to changes in the predicted signaling environment.

Together with the altered callus phenotype observed in vivo, these findings raise the possibility that impaired matrix-associated signaling within OCPs contributes to the abnormal temporal progression of callus maturation following depletion, although the inferred ligand–receptor interactions do not establish direct functional signaling.

## DISCUSSION

Our findings identify embryonically labeled Cx3cr1-lineage cells as contributors to the cellular coordination of adult fracture repair.

These cells persisted across multiple adult tissues, accumulated within the healing callus, and occupied diverse transcriptionally defined populations. Their depletion altered the temporal progression of callus maturation and was accompanied by changes in hematopoietic transcriptional states and predicted osteochondral cell communication. These observations extend the contribution of the embryonically labeled Cx3cr1 lineage beyond its previously described involvement in osteoclast formation, suggesting a broader role in organizing the inflammatory and regenerative environment of the fracture callus.

A central finding was the altered temporal progression of callus maturation following depletion of embryonically labeled Cx3cr1-lineage cells. At 14 dpf, depleted calluses had a lower callus fraction and callus volume, but higher mineralized bone and woven bone fractions. Considered alone, these findings might suggest accelerated repair. However, a higher bone fraction within a proportionally smaller callus does not necessarily indicate greater absolute bone formation or more advanced healing. By 21 dpf, depleted calluses had a greater callus fraction and callus volume, yet lower bone fraction, mineral density, and woven bone fraction than controls. Moreover, while control animals exhibited substantial changes in callus composition and mineralization between 14 and 21 dpf, depleted animals demonstrated comparatively little change over the same interval. Together, these findings suggest that depletion may attenuate or disrupt the normal progression of callus maturation, rather than simply impairing bone formation at an individual time point. Whether this pattern reflects altered initial callus formation, impaired subsequent ossification, abnormal remodeling, or a combination of these processes requires further investigation.

Although embryonic Cx3cr1 labeling has previously been used to investigate early myeloid descendants, in this study, reporter-positive cells were identified within lymphoid, hematopoietic progenitor, osteochondral, and endothelial populations, emphasizing the breadth of transcriptional identities within the labeled cells, and raising the possibility that ontological origin may contribute more broadly to adult repair than previously appreciated. Nevertheless, a temporally restricted Cx3cr1 fate map identifies descendants of cells expressing the promoter during the labeling window; it does not, by itself, establish that all labeled populations arise from a single erythromyeloid progenitor or demonstrate conversion between hematopoietic and mesenchymal lineages. The findings therefore establish the diversity of embryonically labeled cell states while motivating more specific investigation of their developmental relationships.

Further, at the single cell resolution, in several annotated populations, reporter-positive and reporter-negative cells exhibited distinct transcriptional programs. These differences were particularly evident in neutrophil progenitors, hematopoietic stem and progenitor cells, and osteochondral progenitors. Thus, lineage labeling identified heterogeneity that was not captured by a broad cell-type classification. Such differences could reflect persistent developmental influences, distinct maturation states, or differential exposure to local signals. The present data establish an association between embryonic labeling and adult transcriptional state, but do not distinguish among these explanations or establish a fixed, developmentally determined functional identity.

The osteochondral compartment provides a particularly informative example of this heterogeneity. Labeled osteochondral progenitors expressed osteoblast- and matrix-associated genes together with immune-associated transcripts, whereas unlabeled cells showed greater expression of genes associated with cartilage differentiation and endochondral ossification. Predicted communication networks further linked labeled cells to immune and endothelial populations, while unlabeled cells showed stronger connections with proliferative and extracellular matrix-associated programs. These findings suggest that osteochondral populations may differ in their contributions to tissue formation and coordination of the surrounding repair environment. However, expression of MHC class II-associated genes does not establish functional antigen presentation, and differences within this broadly annotated compartment may partly reflect variation in the proportions of more differentiated cell states.

Lineage depletion was accompanied by a coordinated inflammatory and stress-associated transcriptional response across neutrophil progenitors, hematopoietic stem and progenitor cells, and monocytes/macrophages. Enrichment of TNFα–NF-κB, IL6–JAK–STAT3, and inflammatory-response pathways, together with overlapping leading-edge genes, suggests that the effects extended across several hematopoietic populations. Descriptive shifts toward greater myeloid and lower lymphoid representation, accompanied by altered progenitor signature scores, were consistent with a broader permutation of the immune environment. These observations support the hypothesis that embryonically labeled Cx3cr1-lineage cells help regulate the inflammatory conditions accompanying callus maturation. Because transcriptional profiling was performed at a single time point, however, it cannot establish whether inflammation was prolonged, intensified, or shifted in timing, nor whether these changes caused the subsequent skeletal phenotype.

Altered predicted extracellular matrix communication provides a potential link between the hematopoietic response and impaired callus maturation. Depleted calluses exhibited changes in predicted matrix-associated interactions involving hematopoietic populations and reduced collagen–integrin communication within osteochondral progenitors. Together, these findings suggest that lineage depletion may perturb both inflammatory regulation and matrix-associated signals that accompany osteochondral differentiation. The labeled population could therefore support repair through direct participation in skeletal tissues, indirect regulation of neighboring cells, or both. Ligand–receptor inference identifies candidate interactions for testing, but does not demonstrate protein activity, physical cell contact, or a causal mechanism. Selective perturbation and rescue experiments will be needed to determine which interactions contribute to the healing phenotype.

These findings support a model in which embryonically labeled Cx3cr1-lineage cells contribute to the coordination of inflammatory, progenitor, and matrix-associated processes during skeletal repair. Their long-term persistence raises the possibility that developmental history remains relevant to regenerative responses throughout life, although their functional contribution in aged animals remains to be established. Defining the specific labeled populations and signals responsible for the repair phenotype will help determine whether their regenerative functions can be preserved or enhanced to improve fracture healing.

### Limitations of the study

Several limitations define the scope of these conclusions. Systemic depletion of a broadly distributed lineage cannot distinguish the contributions of local callus cells from those of circulating or remote tissue populations, and cell ablation itself may contribute to the inflammatory response. Depletion was also incomplete, leaving the functions of residual labeled cells unresolved. The single-cell depletion cohort included only two biological replicates, and differences in cell-type proportions did not remain significant after correction for multiple comparisons. These compositional findings should therefore be considered exploratory; relative proportions also cannot establish changes in absolute cell numbers. Although ambient RNA correction supported the reporter assignments, independent confirmation of recombination and cellular identity will be particularly valuable for the unexpected stromal and vascular populations. Conversely, failure to detect reporter transcripts does not establish that a cell lacks embryonic lineage labeling. Finally, later healing endpoints and biomechanical testing are needed to determine whether altered callus maturation results in persistent impairment or merely delayed structural recovery.

Further, limitations regarding our microCT analyses and comparisons between 14 and 21 dpf should be recognized, particularly as these analyses consisted of separate cohorts of mice rather than longitudinal measurements of the same animals. Although both cohorts encompassed similar age ranges (4–8 months), and depleted animals at both time points underwent the same embryonic induction and depletion strategy, control animals varied in genotype and treatment conditions. Specifically, the 14 dpf microCT control group included untreated (n = 5), saline-treated (n = 6), and DTx-treated (n = 2) animals, whereas all 21 dpf controls received DTx without embryonic 4-OHT induction. Additionally, the 14 dpf cohort included both male and female mice, whereas the 21-dpf cohort consisted exclusively of males. Although multivariable analyses did not identify a significant effect of sex at 14 dpf, differences in sex composition and experimental conditions between cohorts may nonetheless have introduced confounding effects. These differences limit direct comparisons between time points and our ability to attribute the observed time-by-condition interactions exclusively to lineage depletion. Thus, although the temporal findings are consistent with attenuated callus maturation following depletion, additional studies using consistently matched cohorts are needed to establish the extent to which these differences are attributable to lineage depletion.

## RESOURCE AVAILABILITY

### Lead contact

Requests for further information and resources should be directed to and will be fulfilled by the lead contact and Principal Investigator, Benjamin Alman.

### Materials availability

Materials generated and/or analyzed during this study are available from the lead contact on reasonable request.

### Data and code availability

- Single cell RNA sequencing data that support the findings of this study have been deposited into the Gene Expression Omnibus (GEO) under accession code GSE341264.
- This paper does not report original code.
- All other data supporting the findings of this study or information required to reanalyze the data reported in this paper is available from the lead contact upon reasonable request.

## ACKNOWLEDGMENTS

We extend our sincere thanks to Dr. Yasuhito Yahara, Ph.D for laying the groundwork for this project and establishing the foundational analysis upon which this study was built. We would also like to express our gratitude to Bridgette Furman for her valuable expertise in micro-computed tomography image acquisition and analysis, as well as Dr. Xinyi Ma, Ph.D for guidance on computation pipelines in R. We are also grateful for the technical assistance and support provided by Dr. Bin Li, Ph.D regarding flow cytometry for single cell RNA-sequencing through The Duke Cancer Institute Flow Cytometry Shared Resource (DCI-FCSR). Funding for this work was provided by a T32 Ruth L. Kirschstein Institutional Research Training Grant, the Burroughs Wellcome Fund (GDEP), and grant 5R01AG072058 through the NIH National Institute on Aging.

## AUTHOR CONTRIBUTIONS

Experimental design, B.A., C.M., K.I.; Methodology, C.M., K.I.; Single cell RNA-sequencing cell preparation, C.M., V.P.; Single cell RNA sequencing bioinformatics and analysis, C.M. and E.S.; Animal handling, surgeries and maintenance, C.M., T.N., P.N.; Sample processing and sectioning, C.M., T.N.; Histological staining and imaging, C.M.; microCT data acquisition and analysis, C.M.; writing – original draft, C.M. ; writing – review & editing, C.M. and B.A.; funding acquisition, B.A.

## STAR★METHODS

### KEY RESOURCES TABLE

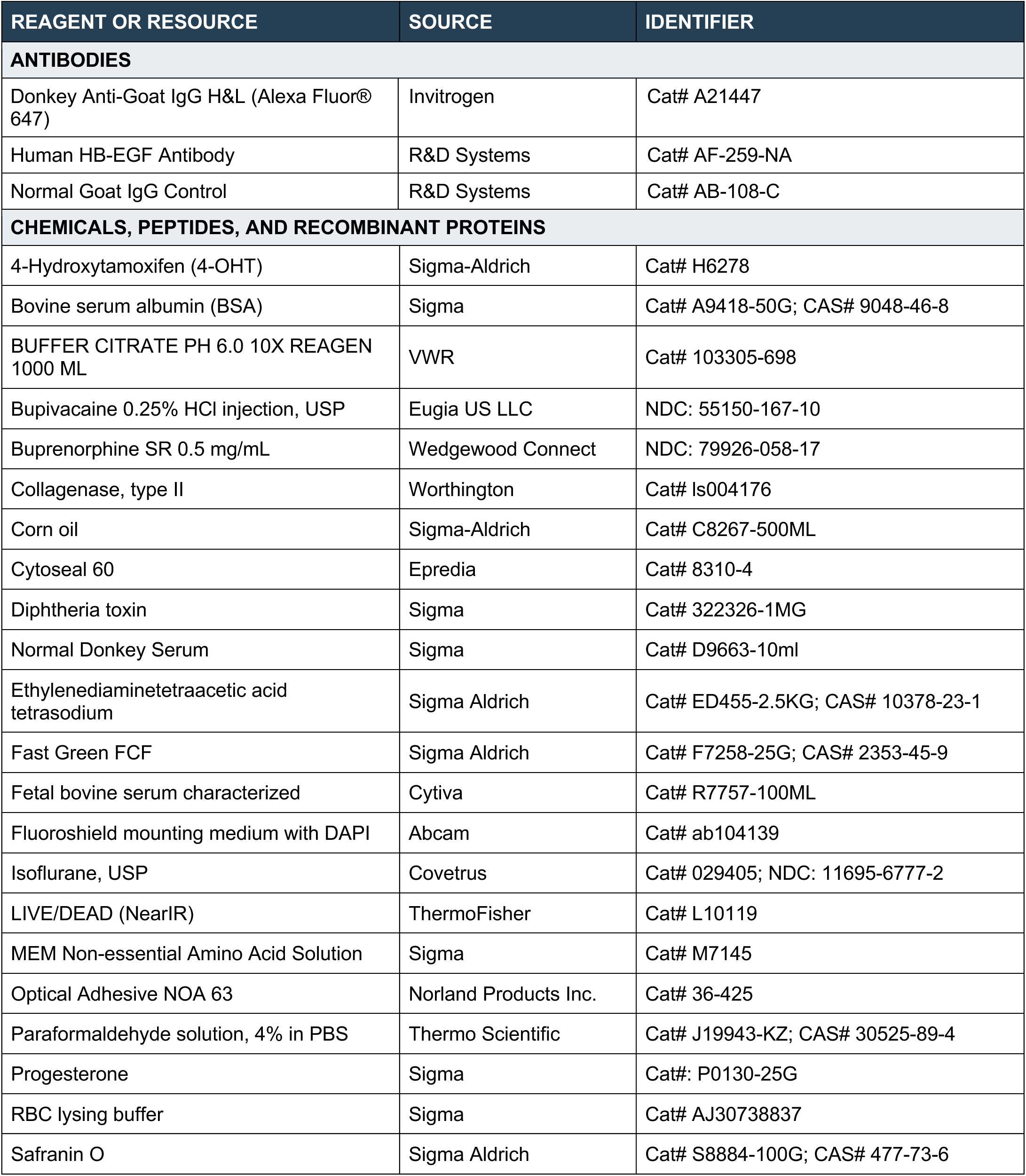
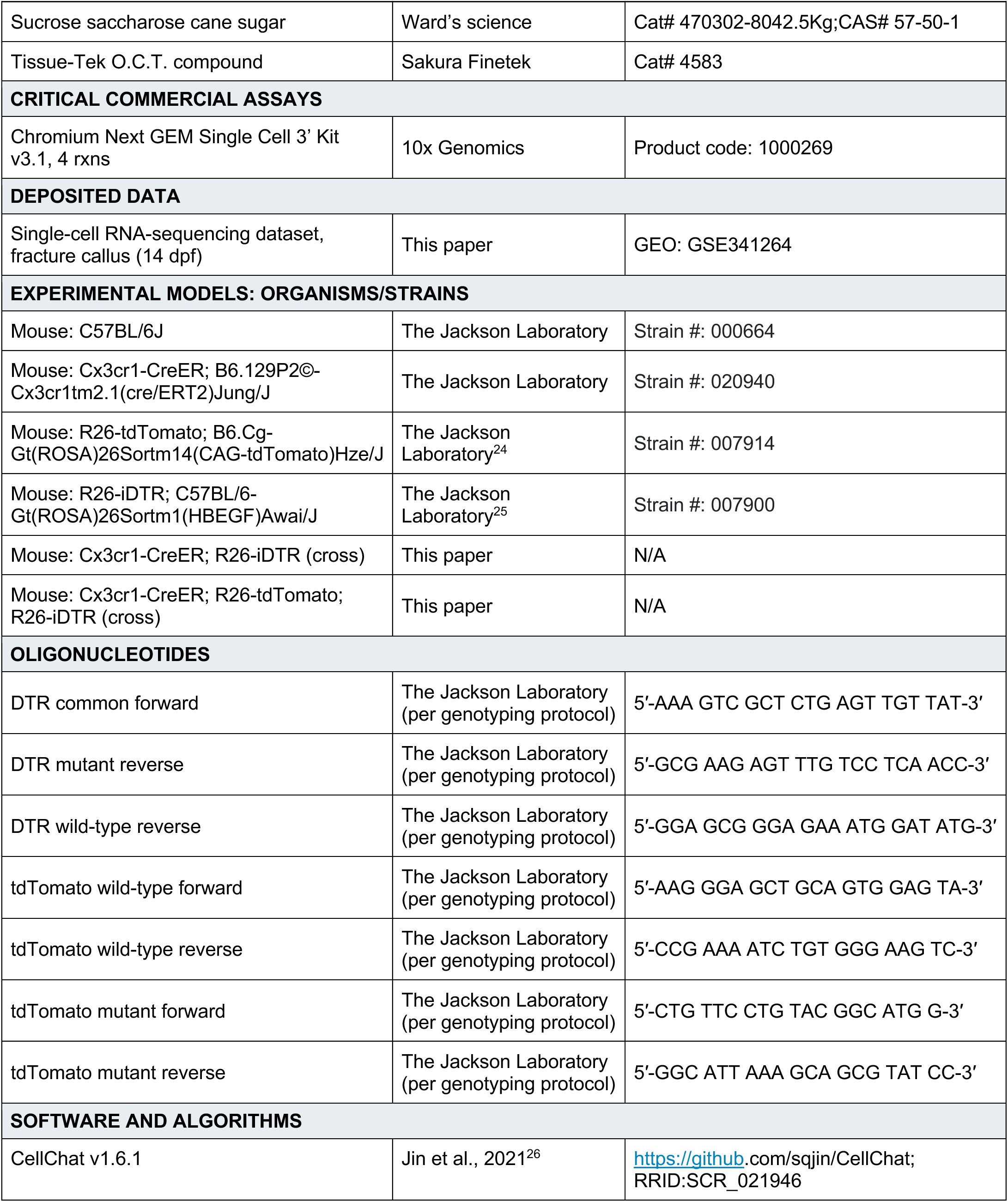
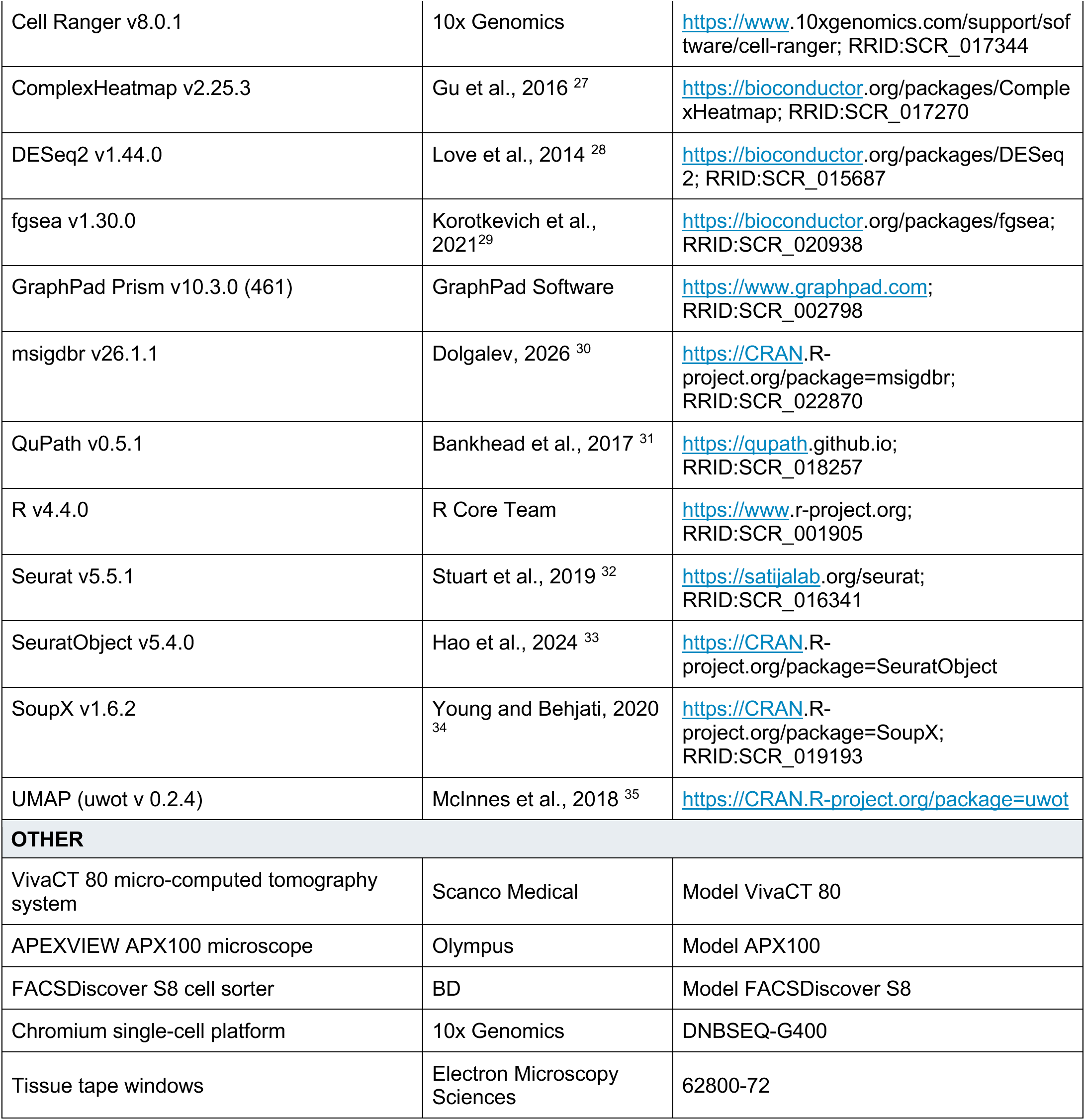

### METHOD DETAILS

#### Mouse models

All animals used were under the approved protocol by the Institutional Animal Care and Use Committee of Duke University. Mice were housed in a temperature-controlled room with a 12h light/dark cycle and had access to chow and water ad libitum. C57BL/6J, Cx3cr1CreER (B6.129P2(C)-Cx3cr1tm2.1(cre/ERT2)Jung/J), R26tdTomato (B6.Cg-Gt(ROSA)26Sortm14(CAG-tdTomato)Hze/J^24^ and R26iDTR (C57BL/6-Gt(ROSA)26Sortm1(HBEGF)Awai/J)^25^ were purchased from Jackson laboratory. Cx3cr1CreER and R26iDTR mice were mated to generate *Cx3cr1^CreER/+^*; *R26^LSL −DTR/+^.* We genotyped each strain by PCR according to Jackson Laboratory instructions. For genotyping, a common DTR forward (AAA GTC GCT CTG AGT TGT TAT) was utilized in tandem with a mutant reverse (GCG AAG AGT TTG TCC TCA ACC) and a wild-type reverse (GGA GCG GGA GAA ATG GAT ATG). tdTomato mice were genotyped using a wild-type forward (AAG GGA GCT GCA GTG GAG TA), wild-type reverse (CCG AAA ATC TGT GGG AAG TC), mutant forward (CTG TTC CTG TAC GGC ATG G), and mutant reverse (GGC ATT AAA GCA GCG TAT CC) as indicated by Jackson Laboratry.

For experiments requiring tdTomato pulse labeling for cell visualization and for single cell RNA-sequencing mapping, male mice with genotype *Cx3cr1^CreER/CreER^; R26^LSL − tdTomato/LSL − tdTomato^* were crossed with female *R26*^LSL − DTR/LSL − DTR^ to generate *Cx3cr1*^CreER/+^; *R26* ^LSL − tdTomato/ LSL − DTR^. For functional depletion experiments, male mice with genotype *Cx3cr1^CreER/CreER^* were crossed with female *R26*^LSL − DTR/LSL − DTR^ to generate *Cx3cr1*^CreER/+^; *R26* ^LSL − DTR/+^. We defined embryonic development based on the date of vaginal plug formation, denoting the morning of plug checks as embryonic day 0.5 (E0.5), due to murine ovulation occurring in the middle of the dark cycle. To achieve Cre recombination in our cells of interest, at E9.5, we intraperitoneally injected pregnant females with 75 μg per g body weight of 4-hydroxytamoxifen (4OHT, Sigma-Aldrich, H6278 50mg) dissolved in ethanol and diluted in corn oil (Sigma-Aldrich, C8267-500ML). 4OHT was supplemented with 37.5 μg per g body weight progesterone (Sigma, P0130-25G) to avoid fetal abortions. At E19.5, pregnant dams were sacrificed, and pups were obtained via a postmortem cesarean section and placed under the care of a foster mother. Young mice were distinguished as 4-8 months old and aged mice 24-26 months old.

#### Diphtheria toxin-mediated cell depletion

Diphtheria Toxin (Sigma, 322326-1MG) was reconstituted under Biosafety Level 2 (BSL-2) containment. To generate stock solution of 2mg/ml, 500 µl of sterile 1× PBS was injected into the original 1 mg vendor vial of Diphtheria Toxin. After lyophilized cake was fully dissolved, the solution was transferred to a DNA LoBind® Tube (Eppendorf Catalog No. 022431021). Aliquots generated were snap-frozen on dry ice and then transferred to -80°C freezer for longer-term storage. On injection dates, aliquoted stock solutions were diluted to 10µg/mL, and injection dosing was 25 ng per gram body weight. For best tolerance, mice were injected for six days with one rest day after third injection, and final injection on date of fracture.

#### Transverse tibial fracture

Mice were anesthetized with 1-4% Isoflurane (Covetrus, 029405; NDC: 11695-6777-2). A small, longitudinal incision was made through the skin proximal to the patellar tendon, and a 0.5 mm hole was drilled above the tibia tuberosity, and an insect pin is inserted into the intramedullary space for stabilization. The tibialis anterior is then parted, and a perpendicular cut is made across the center of the tibial shaft. Buprenorphine SR (Wedgewood Connect, NDC: 79926-058-17) and Bupivacaine (Eugia US LLC, NDC: 55150-167-10) are supplied for pain relief and as a regional anesthetic respectively. Sutures are then used to close the wound, and for 72 hours animals are post-operatively monitored for ambulation, food consumption, urination and defecation, and body condition.

#### Micro-computed tomography

To obtain both qualitative and quantitative 3D measures of the fracture callus, fractured and contralateral limbs were scanned using a VivaCT 80, Scanco system (Brüttisellen, Switzerland). Contralateral limbs were utilized as means of normalization. A semi-automated, dual-thresholding segmentation method was used to evaluate fracture healing and specifically separate naïve/woven bone and callus from the denser cortical bone. Therefore, two distinct mineral density thresholds were measured: A higher threshold (e.g., >350 mg HA/cm³) was used to isolate well-mineralized Bone Volume (BV) and a lower threshold window (e.g., 100–350 mg HA/cm³) was used to isolate newly formed, low-density Callus Volume (CV). Both parameters were normalized to the total volume (TV) which was defined as the entire region of interest encompassing the fracture zone and reported as mature bone volume fraction (BV/TV, %) and newly formed callus volume fraction (CV/TV, %). In totality, quantified parameters included Bone Volume (BV, mm^3^), Total Volume (TV, mm^3^), Callus Volume (CV, mm^3^), Bone Fraction (BV/TV), Mean Bone Mineral Density (BMD, gHA/cm^3^) and Mean Tissue Mineral Density (TMD, gHA/cm^3^). Quantifications were done using PRISM software, and statistical evaluations between control and depleted conditions were performed with a two-tailed unpaired parametric t-test with Welch’s correction. Data are presented as mean with 95% confidence interval. To determine whether sexes could be combined at 14 dpf, we tested Condition × Sex interactions for outcomes with a significant condition effect; no significant interaction was detected (BV/TV, p = 0.1899; Bone Mineral Density, p = 0.1371; Tissue Mineral Density, p=0.4196; CV/TV, p = 0.4725), supporting pooling of sexes for subsequent analyses.

To account for potential covariate effects on microCT outcomes, multivariable linear regression models were additionally performed, incorporating experimental condition, age at fracture, and distance from the proximal growth plate, with sex included as an additional covariate for the 14 dpf cohort. To evaluate differences in the temporal progression of fracture repair, microCT outcomes from the independent 14- and 21-dpf cohorts were analyzed using ordinary two-way ANOVA, with time point, experimental condition, and their interaction included as factors. Šídák’s multiple-comparisons test was used for post hoc comparisons between groups and time points.

In our functional analyses, depleted animals at both 14 and 21 dpf were generated using the same embryonic induction and diphtheria toxin administration strategy. Control animals, however, differed in genotype and treatment conditions across experimental cohorts. At 14 dpf, the microCT control group included untreated, saline-treated, and DTx-treated animals, whereas 21 dpf controls consisted of DTx-treated mice that had not undergone embryonic 4OHT induction. The genotype, sex, treatment conditions, and sample sizes for each cohort are provided in Table S1a,b. Given these differences, comparisons between time points were interpreted with consideration of potential cohort-associated confounding.

#### Histological frozen sections

Limbs were fixed for 24-48 hours, and soft tissue were fixed for 4-6 hours, all at 4°C in 4% paraformaldehyde (PFA) with gentile agitation. Limbs and soft tissue were then washed with phosphate-buffered saline (PBS) and underwent cryo-preservation, beginning with 24 hours in 15% sucrose, followed by another 24 hours in 30% sucrose, all at 4°C with gentle agitation. Tissues were then embedded in Tissue-tek O.C.T. compound (Sakura Finetek, Cat# 4583) within plastic cassettes and solidified on dry ice. Once solidified, samples were transferred to a -80°C freezer overnight, followed by storage in -20°C. To section the non-decalcified limbs, tape transfer was applied to ensure the bone and callus remained structurally sound for further histological analyses. Slides were prepared using Norland Optical Adhesive NOA 63 (Norland Products Inc., Stock #36-425). Tissue tape windows (Electron Microscopy Sciences, 62800-72) were used to transfer frozen sections onto slides, followed by a UV flash to cure the adhesive. For immunofluorescent imaging, nuclei were stained with DAPI – Aqueous, fluoroshield (abcam, AB104139) and sections were visualized using a Leica DFC340 microscope. All images were acquired with the same exposure and gain.

#### Histological paraffin sections

For paraffin-embedded sections and analysis, fractured limbs were harvested, fixed in 4% PFA, PBS washed, and then decalcified for 14-16 days in 14% Ethylenediaminetetraacetic acid (EDTA) solution. Once limbs attained desired pliability, the tissues were dehydrated through graded ethanol, cleared with xylene, and then infiltrated by molten paraffin. Limbs were then paraffin embedded and sectioned at a thickness of 5µm, followed by deparaffinization and staining. Regional histomorphometric images for SafraninO/Fast green were acquired using an Olympus APEXVIEW APX100 scanning microscope and analysis was performed on Safranin O/Fast Green-stained sections using QuPath ^31^. A 500 × 500 µm^2^ sampling window was positioned at each periosteal callus apex, defined by the maximal projection of the mineralized/chondrogenic callus from the pre-existing cortical surface rather than the outermost extent of surrounding fibrous tissue. Within each sampling window, the callus region of interest (ROI) was manually delineated, excluding background, muscle, non-tissue spaces, and identifiable pre-existing cortical bone. Woven bone was manually delineated based on tissue morphology and staining characteristics. Tissue-specific area fractions were calculated as the area occupied by the tissue of interest divided by the total analyzed tissue area. Both periosteal callus regions were analyzed for each section, and analyses were performed blinded to experimental condition.

#### Single cell RNA-sequencing library preparation

As described previously, 3 control and 3 depleted mice underwent transverse tibial fractures, and tissue was collected 14 dpf. Additional mouse details can be found in Table S11. For tissue collection, the fracture callus (∼1mm proximal and distal to the fracture line) was isolated after removal of the intramedullary pin, and surrounding soft tissue was removed. Tissue was mechanically minced and enzymatically digested in dissociation buffer (1% w/v Type II collagenase, 0.5% w/v BSA) for 1 hour at 37°C with gentle agitation, then quenched with FBS. The homogenate was filtered through a 30 µm filter, washed with PBS, and treated with red blood cell lysis buffer. Cells were then neutralized with 600µl cold FACS buffer (46.8ml sterile PBS, 200µl 0.5M EDTA, 2.5mL 100% HI FBS, 500µl non-essential amino acids 100x stock). Cells were then spun and resuspend in 1:2000 dilution NearIR for live/dead staining. Following 30-minute incubation, cell suspension was washed in cold FACS buffer and filtered through 30µm into final FACS tubes. Cells were sorted on a FACSDiscover S8 (BD) after gating to exclude debris (SSC-A/FSC-A), select singlets (FSC-A/FSC-H), and select live cells based on live/dead stain. Approximately 500,000 live cells were collected per animal, and single-cell libraries were generated using the 10x Genomics Chromium Single Cell 3’ v3 chemistry of which 18,000 were loaded onto the 10x Genomics Chromium platform for single-cell RNA sequencing.

#### Single cell data processing and quality control

FASTQ files were processed using Cell Ranger v8.0.1 (10x Genomics) with a custom reference transcriptome (mm39_tdTomato-wpre), consisting of the mm39 (GRCm39) mouse genome with a tdTomato reporter transgene sequence and WPRE element added, arranged as 5’-tdTomato-linker-WPRE-3. Processed data files consist of barcodes.tsv.gz (cell barcode list), features.tsv.gz (gene/feature list), and matrix.mtx.gz (sparse gene expression count matrix) for each sample, as output by Cell Ranger’s filtered feature-barcode matrix. Data were then integrated and analyzed using Seurat v5 ^32, 33^. To eliminate empty droplets, doublets, and dead cells, as well as cells with high mitochondrial DNA expression, we applied a filtering criterion of a minimum 200 genes detected, minimum 1,000 UMI counts, maximum 6,000 genes detected (to exclude putative doublets), <10% mitochondrial reads, <5% hemoglobin reads, and log10(genes/count) > 0.80 to exclude low-complexity transcripts. We then normalized, anchored and integrated the filtered cells and performed the non-linear dimensional reduction by Uniform Manifold Approximation and Projection (UMAP) with a resolution = 0.2 and dims = 1:14 ^35^. SoupX was also implemented to estimate contamination fraction (rho), and contamination consistency across libraries/mice, to address ambient matrix RNA and gauge how much of the RNA signal in each droplet might be free-floating RNA from lysed/damaged cells, rather than RNA truly belonging to that cell ^34^. This was particularly important for assessing the quality and legitimacy of the small Tomato+ population and ensure signal was not due to ambient RNA or RNA contamination contributing weak tdTomato counts. Following SoupX analysis, 0 cells changed from raw tdTomato+ to SoupX-corrected tdTomato− across all libraries (Table S3).

#### Generation of endothelial cell cluster

To further resolve cell populations within the tdTomato+ compartment, we subsetted all tdTomato+ cells from the full callus dataset and performed independent reclustering. This analysis identified a discrete endothelial cell cluster, marked by canonical endothelial genes (*Cdh5, Pecam1, Kdr*), that was not resolved as an independent population in the original full-dataset clustering. To determine the origin of these cells within the full callus object, we traced the parent cluster identity of each tdTomato+ endothelial cell and found that 100% originated from the osteochondral progenitor cluster, indicating that endothelial cells were transcriptionally similar enough to be merged with this population during initial unsupervised clustering. To enable direct comparison of endothelial cell states based on tdTomato status as well as treatment condition, we therefore defined an endothelial subset within the osteochondral progenitor cluster based on co-expression of *Cdh5, Pecam1*, and *Kdr* (WhichCells(), expression > 0 for all three markers) and analyzed this population separately in subsequent Tomato+ vs Tomato− and Control vs Depleted comparisons.

#### Pseudobulk

To avoid pseudo-replication in our analyses, gene expression was aggregated to pseudobulk profiles per [cluster × mouse × tomato status], and differential expression between conditions was tested using DESeq2 ^28^. Gene set enrichment analysis was performed using fgsea^29^ against the MSigDB Hallmark gene set collection accessed via the msigdbr^30^ R package. To test whether cell-type proportions differed between various conditions [Tomato+ and Tomato- Control mice / Control and Depleted full-tissue samples], we used propeller (speckle package), which applies a variance-stabilizing transformation to per-sample cluster proportions followed by a moderated t-test, correcting for multiple comparisons via FDR.

#### CellChat

CellChat was used to analyze and visualize cell-cell communication networks. We used the mouse ligand-receptor database – CellChatDB.mouse, CellChat’s built-in curated interaction database – to identify overexpressed genes/interactions and compute communication probabilities as well as pathway-level communication and aggregate communication networks^26^. Cluster marker gene expression was visualized using ComplexHeatmap^27^.

## SUPPLEMENTAL INFORMATION

**Figure S1.**
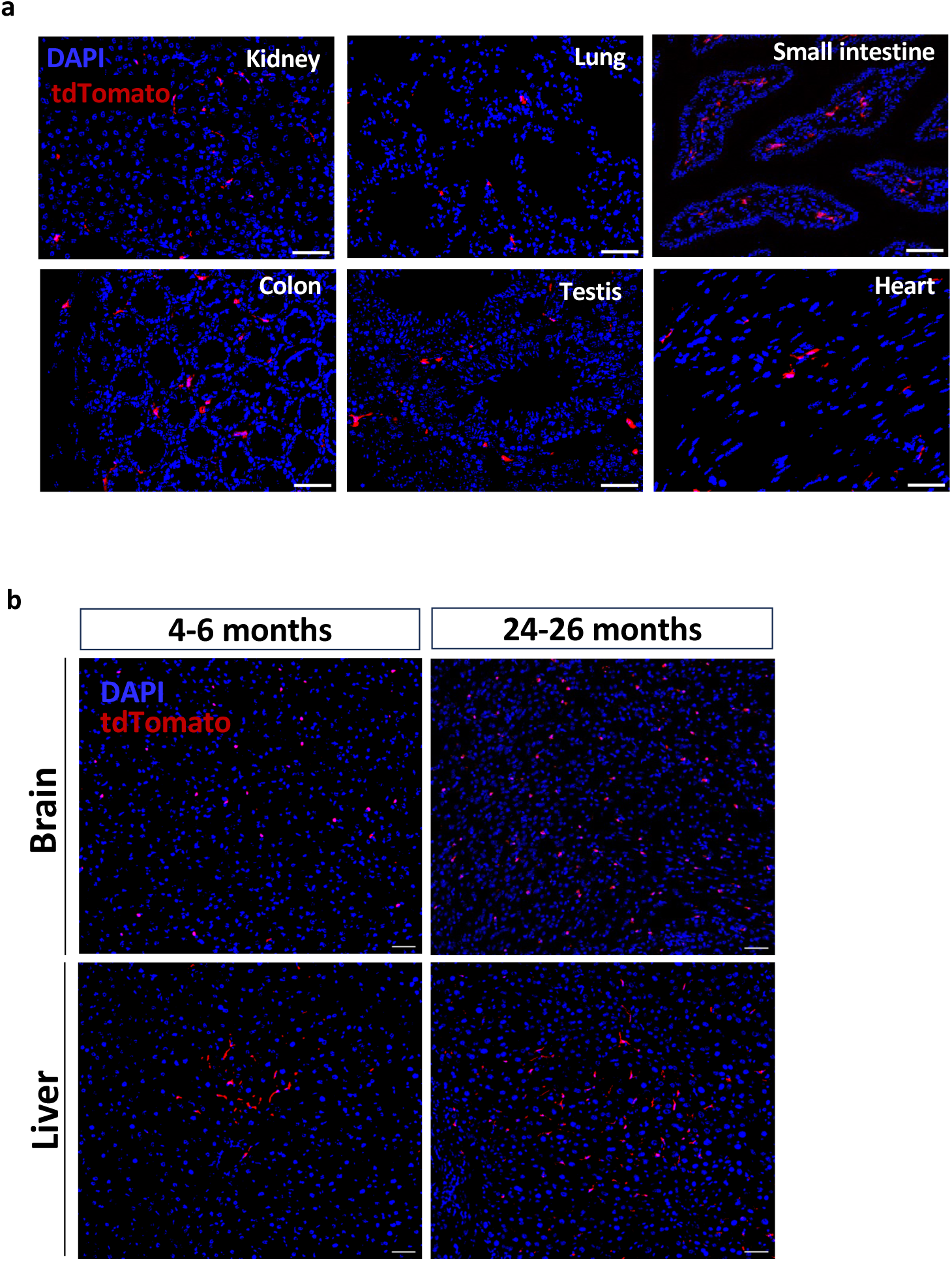
Validation and tissue distribution of embryonically labeled Cx3cr1-lineage cells. **a.** Representative fluorescence images demonstrating tdTomato+ cell localization in the kidney, lung, small intestine, colon, testis, and heart of adult unfractured mice. DAPI (blue) labels nuclei, and tdTomato fluorescence is shown in red. Scale bars, 50 µm. **b.** Representative fluorescence images of brain and liver sections from young (4–6 months) and aged (24–26 months) lineage-labeled unfractured mice. DAPI (blue) labels nuclei, and tdTomato fluorescence is shown in red. Scale bars, 50 µm.

**Figure S2.**
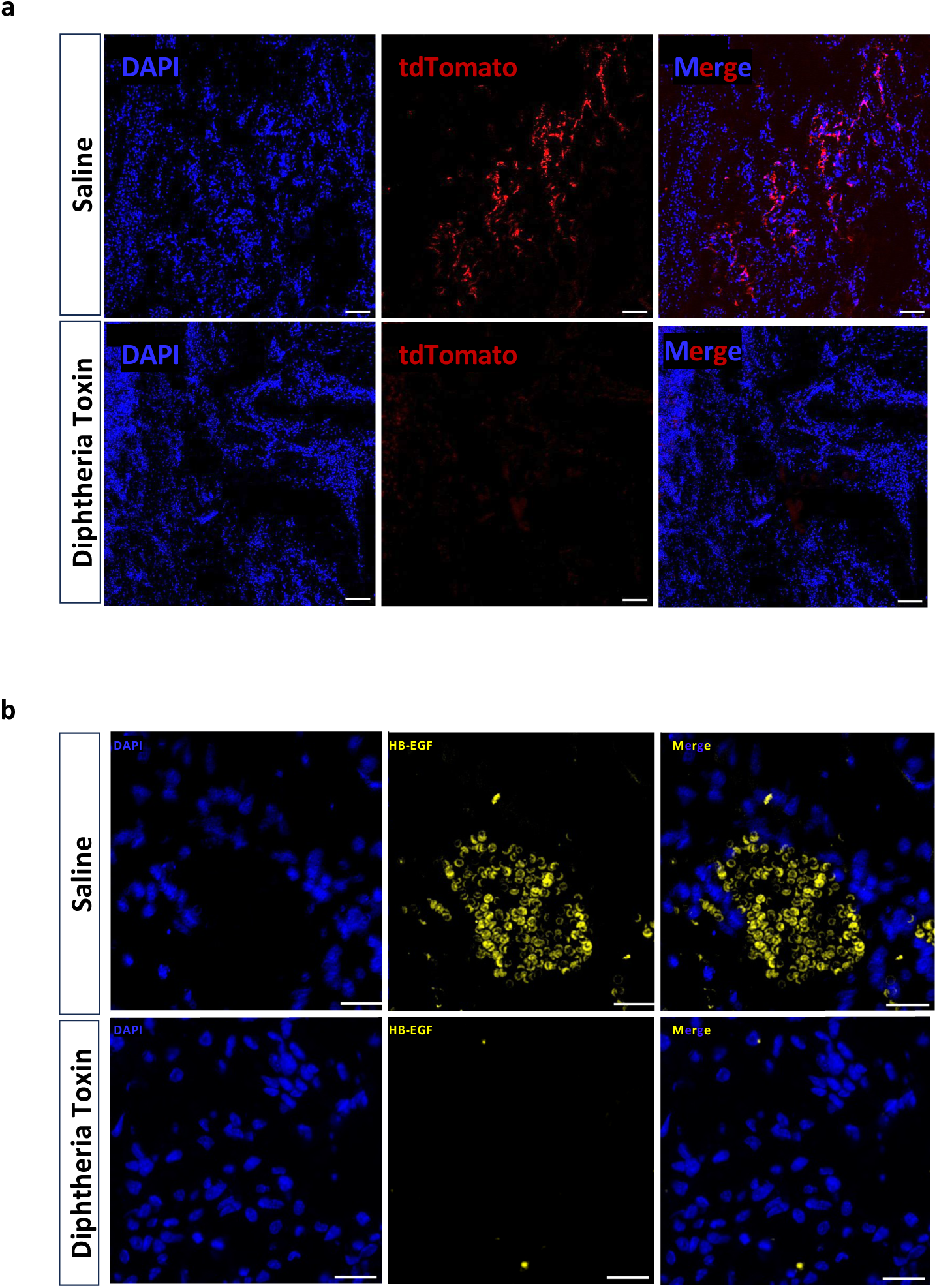
Qualitative assessment of Cx3cr1-lineage depletion following diphtheria toxin administration in 14 dpf callus. **a.** Representative fluorescence images of fracture calluses collected at 14 days post fracture (dpf) from saline-treated controls (top) and diphtheria toxin (DTx)-treated mice (bottom), demonstrating reduced tdTomato fluorescence following treatment. DAPI (blue) labels nuclei, and tdTomato fluorescence is shown in red. Scale bars, 100 µm. **b.** Representative fluorescence images of 14 dpf fracture callus from saline-treated control (top) and Diphtheria Toxin (DTx)-treated mice (bottom), demonstrating reduction of HB-EGF+ lineage-labeled cells following depletion. Nuclei were stained with DAPI mounting media. Yellow pseudocolor represents HBEGF+ cells (FarRed 647nm secondary fluorophore used), scale bar = 20 µm.

**Figure S3.**
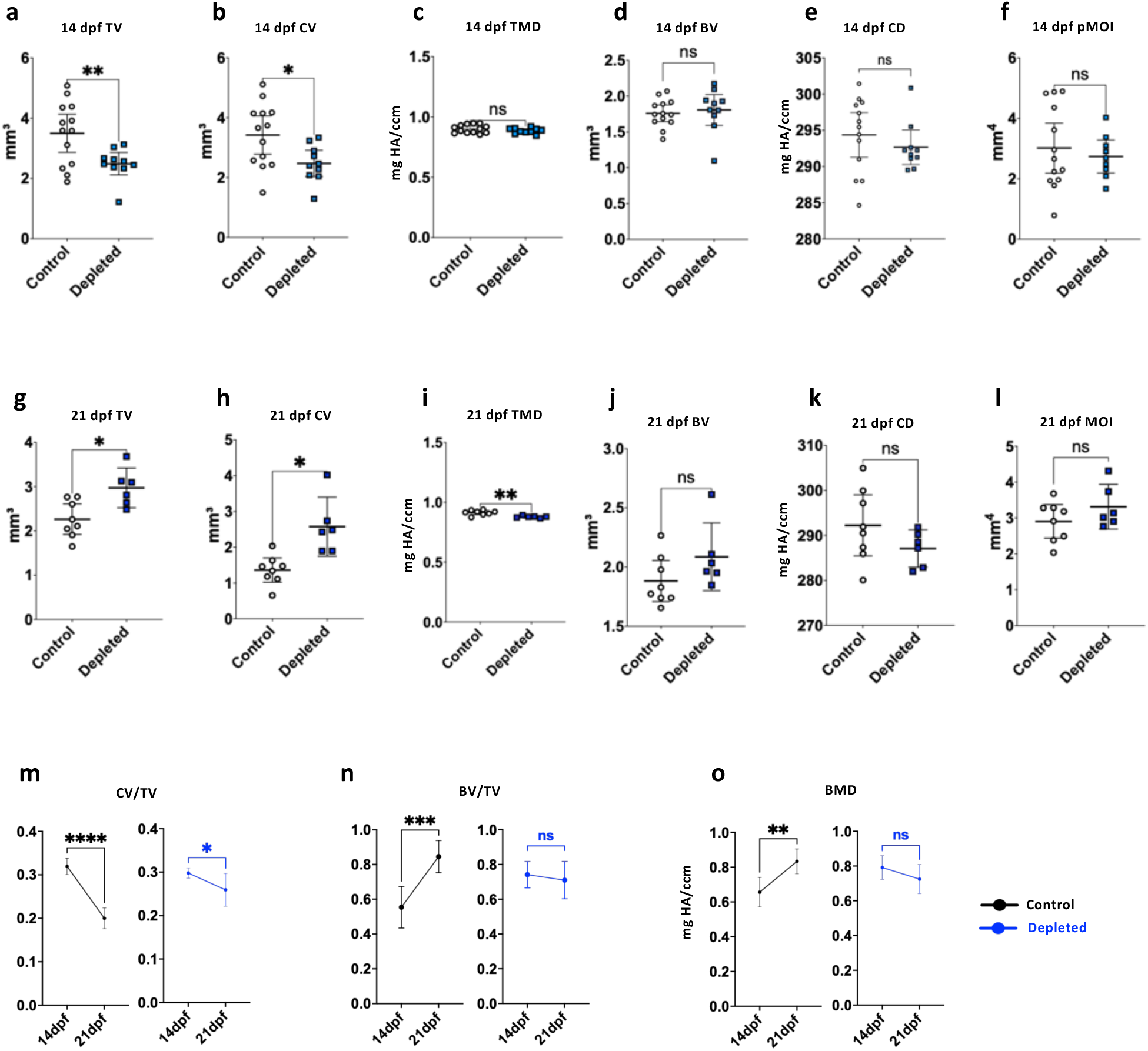
Additional microCT measurements and temporal analyses of fracture repair following Cx3cr1-lineage depletion. **a–f.** Microct quantifications at 14 dpf for total volume (TV), callus volume (CV), tissue mineral density (TMD), bone volume (BV), callus density (CD), and polar moment of inertia (pMOI).**g–l.** Same parameters as previously stated but applied to 21 dpf mice. When applicable, fracture callus data was normalized to contralateral limb; statistical test used for these parameters was an unpaired t test with Welch’s correction and plots display mean with 95 CI. Individual points represent biological replicates. **m–o.** Quantifications of callus fraction (CV/TV), bone fraction (BV/TV), and bone mineral density (BMD) between time points and conditions. Two-way ANOVA with Šídák’s multiple-comparisons test used: significant time × condition; data presented as mean with 95 confidence interval. CV/TV Time × condition interaction *p* = 0.0002, BV/TV Time × condition interaction *p* = 0.0029, BMD Time × condition interaction *p* = 0.0028; ns = p ≥ 0.05; * = p ≤ 0.05; ** = p ≤ 0.01, *** = p ≤ 0.001, **** = p ≤ 0.0001. See Figure 2.

**Figure S4.**
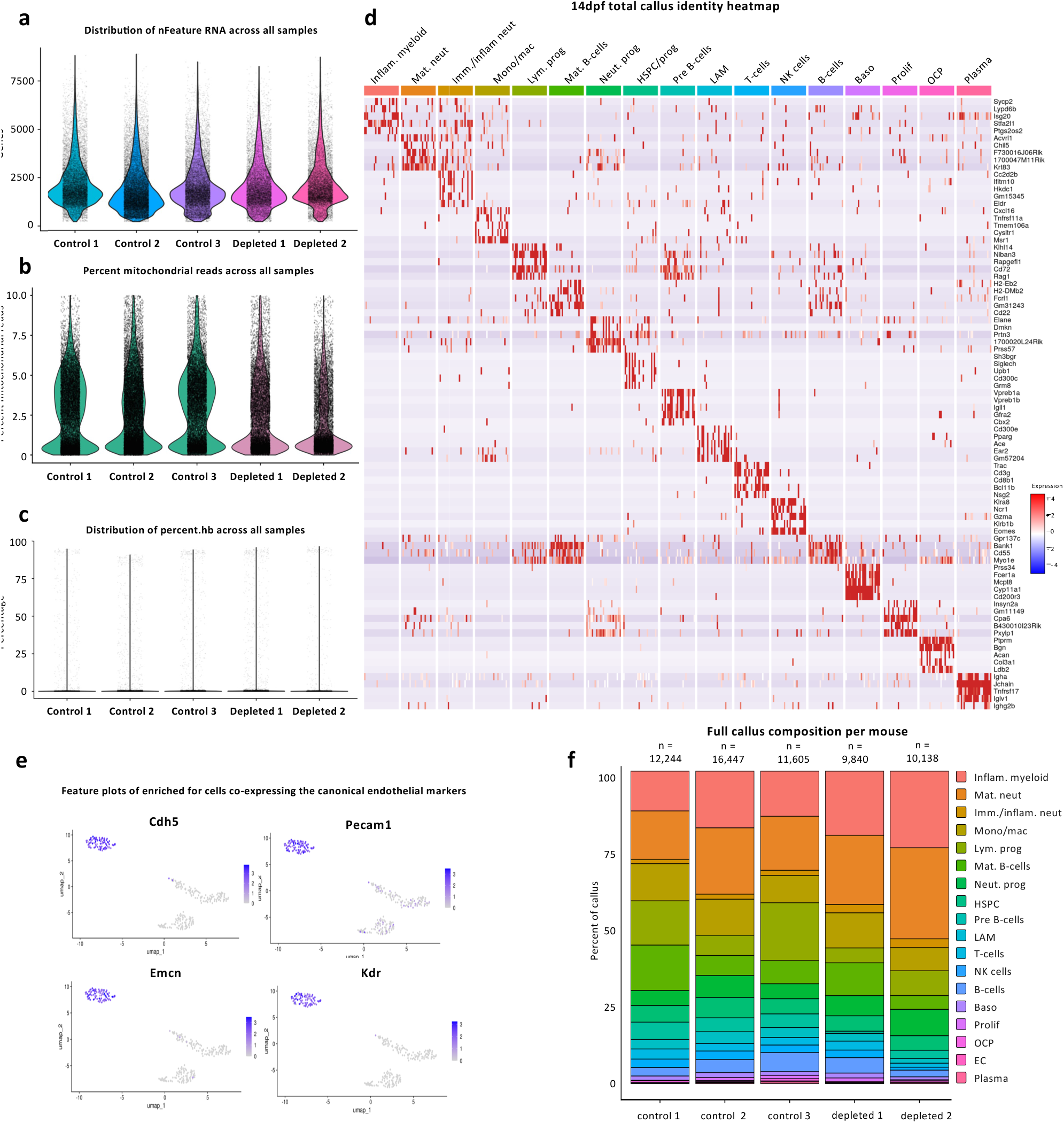
Quality control and identification of the 14 dpf single-cell transcriptomic dataset. Quality-control metrics were evaluated independently for each of the five 14 dpf fracture-callus libraries prior to downstream analysis. **a.** Distribution of the number of detected genes per cell (nFeature_RNA). Cells with >6,000 detected genes were excluded as putative doublets. **b.** Distribution of the percentage of reads mapping to mitochondrial genes (percent.mt). Cells with mitochondrial transcript fractions ≥10 were excluded to remove low-quality cells with elevated mitochondrial RNA content. **c.** Distribution of the percentage of reads mapping to hemoglobin genes (percent.hb). Cells with hemoglobin transcript fractions ≥5 were excluded to reduce erythrocyte-associated contamination. Violin plots show the distribution of each quality-control metric within the three control and two depleted biological replicates. **d.** Heatmap showing representative marker genes identified across transcriptionally defined cell populations in the 14 dpf fracture callus using Seurat’s FindAllMarkers function. Columns represent individual cells grouped according to their annotated cell type, and rows represent marker genes. Expression values are scaled by gene across the plotted cells, with red indicating relatively higher expression and blue indicating relatively lower expression. Distinct cluster-associated expression patterns support the assigned cellular annotations. Endothelial cells were subsequently identified as a distinct population within the original osteochondral progenitor cluster and reannotated separately. **e.** Control osteochondral progenitor cells were reclustered, and a discrete subpopulation enriched for cells co-expressing the canonical endothelial markers *Cdh5*, *Pecam1*, and *Kdr* was identified and reannotated as endothelial cells. Feature plots show expression of *Cdh5*, *Pecam1*, *Emcn*, and *Kdr* across the reclustered osteochondral progenitor population. Each point represents an individual cell positioned according to UMAP coordinates, with greater color intensity indicating higher relative expression. Coordinated expression of endothelial-associated markers within the identified subcluster supported its endothelial annotation. **f.** Cell-type composition shown separately for each biological replicate. Numbers above individual bars indicate the total number of cells retained from each mouse in the final analyzed dataset. Each bar is normalized to the total number of recovered cells from that mouse. These plots describe relative cellular composition and do not represent absolute cell abundance within the fracture callus. See Figure 3.

**Figure S5.**
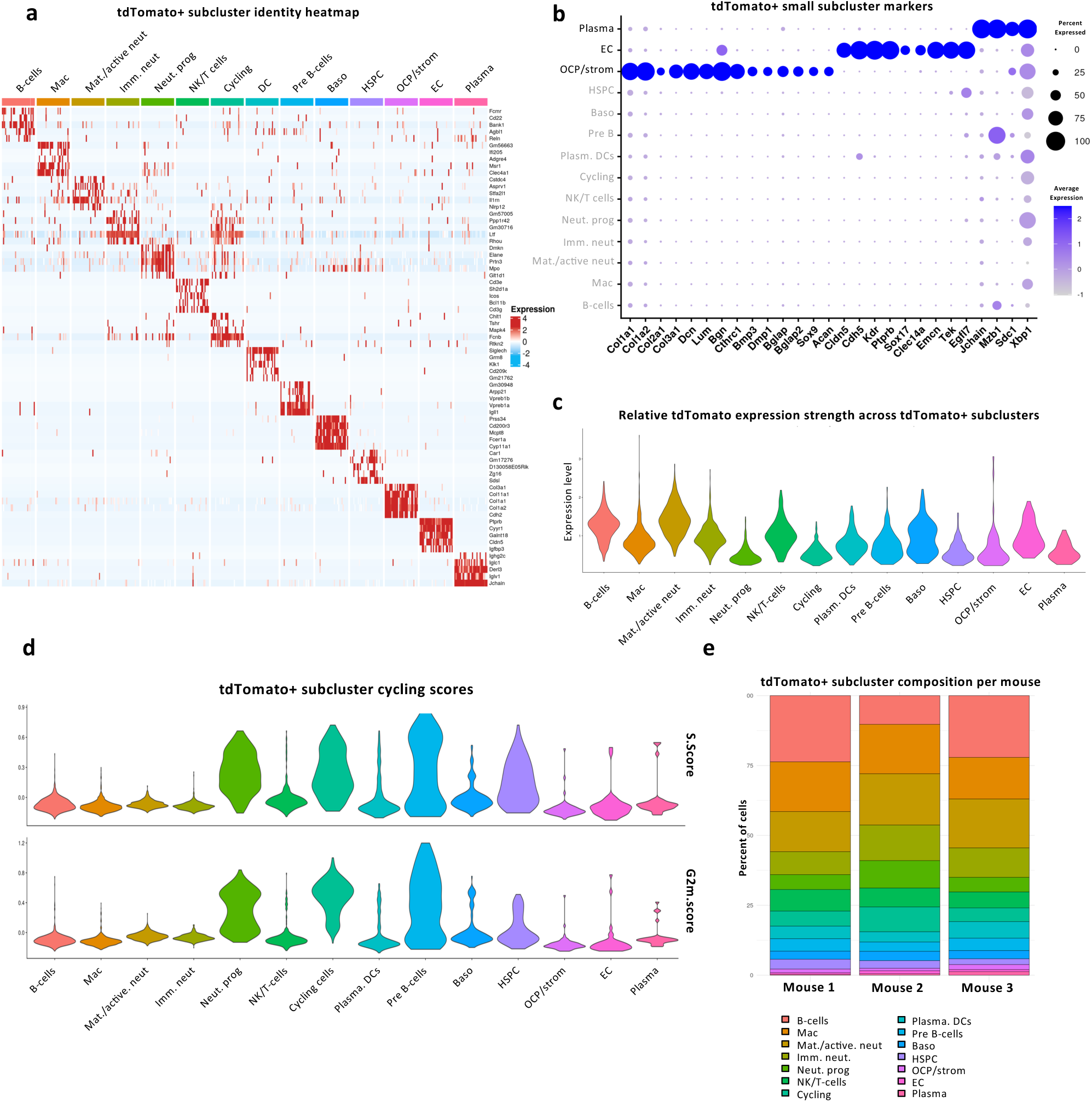
Transcriptional characterization of tdTomato+ subclusters. **a.** Heatmap showing representative marker genes identified across transcriptionally defined cell populations in the subset consisting of control tdTomato+ cells using Seurat’s FindAllMarkers function. Columns represent individual cells grouped according to their annotated cell type, and rows represent marker genes. Expression values are scaled by gene across the plotted cells, with red indicating relatively higher expression and blue indicating relatively lower expression. Distinct cluster-associated expression patterns support the assigned cellular annotations. **b.** Dot plot showing expression of lineage-associated markers across tdTomato+ subclusters from control fracture calluses, with emphasis on the three smallest populations: plasma cells, endothelial cells, and osteochondral progenitor/stromal cells. Dot size represents the percentage of cells within each subcluster expressing a given gene, and color intensity represents relative average expression of that gene across subclusters. **c.** Distribution of tdTomato transcript expression across tdTomato+ subclusters; violin plots show the distribution of tdTomato expression among transcript-detected tdTomato+ cells within each annotated subcluster from control fracture calluses. **d.** Cell-cycle-associated transcriptional scores across tdTomato+ subcluster violin plots show S-phase (S.Score) and G2/M-phase (G2M.Score) cell-cycle scores. Scores reflect relative expression of gene sets associated with S phase and G2/M phase, respectively, within individual cells. **e.** Stacked bar plots show the relative cellular composition of the transcript-detected tdTomato+ compartment within each of the three control biological replicates. Each bar represents one mouse and is normalized to the total number of tdTomato+ cells recovered from that mouse; colored segments indicate the percentage assigned to each tdTomato+ subcluster. See Figure 3.

**Figure S6.**
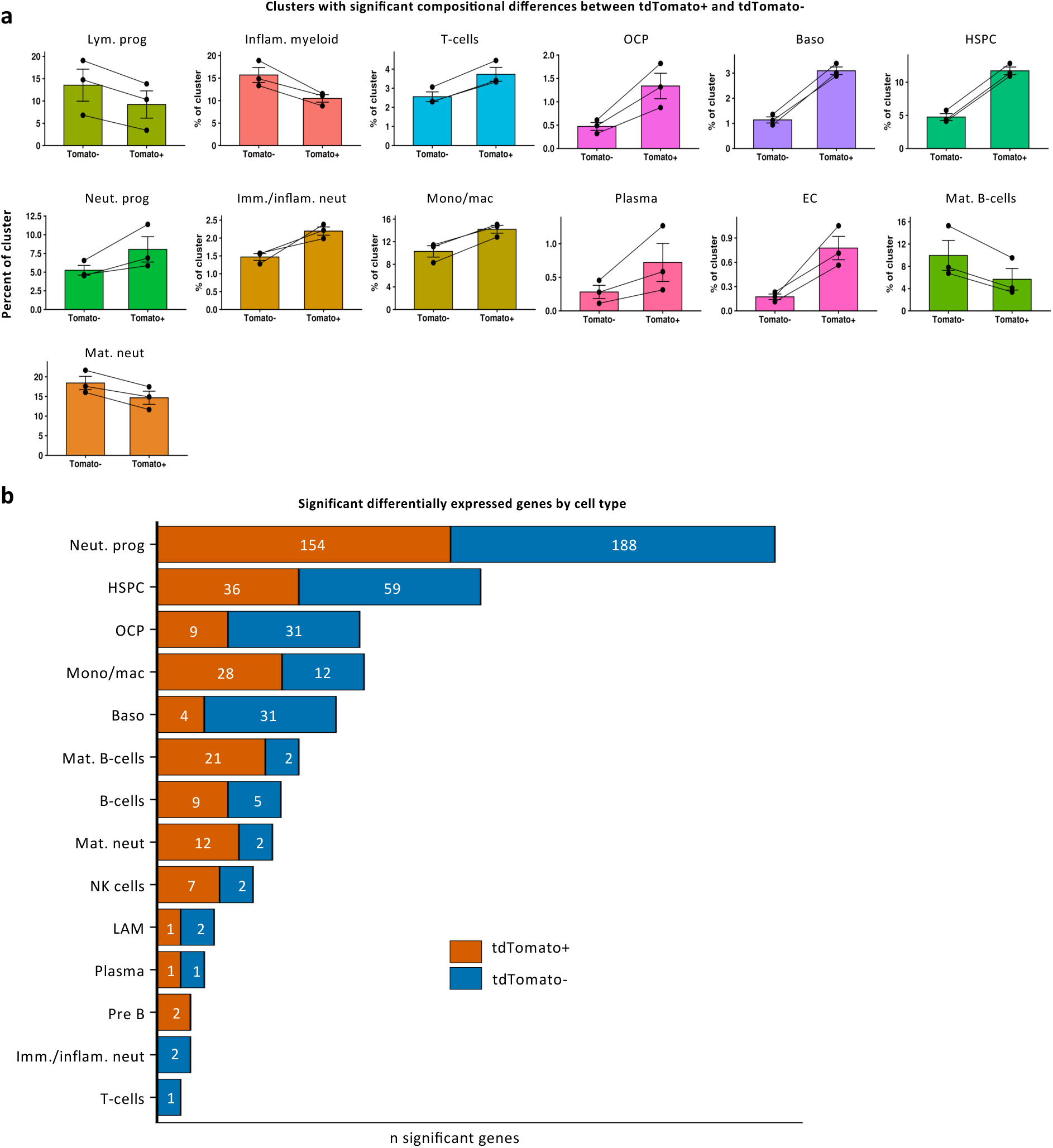
Cell-type representation according to tdTomato transcript detection status in control fracture calluses. **a.** Relative cell-type composition was compared between cells with detectable (tdTomato+) and undetectable (tdTomato−) tdTomato transcript within each of the three control biological replicates. For each annotated population, points represent the percentage of tdTomato+ or tdTomato− cells assigned to that cell type within an individual mouse, with paired measurements from the same mouse connected. Differences in relative representation were assessed using Propeller analysis with correction for multiple testing; comparisons reflect differences associated with detectable tdTomato expression rather than absolute lineage membership. **b.** Pseudobulk differential expression analysis was performed separately within each annotated cell type to compare cells with detectable (tdTomato+) versus undetectable (tdTomato−) tdTomato transcript among the three control biological replicates. Raw counts were aggregated by mouse and tdTomato detection status, such that each mouse served as the biological replicate. Bars indicate the number of significantly differentially expressed genes with higher expression in tdTomato+ cells (orange) or tdTomato− cells (blue). Cell types with no significant differentially expressed genes are not shown. The tdTomato reporter transcript is included in the total DEG count but excluded from downstream biological interpretation and gene-level summaries.

**Figure S7.**
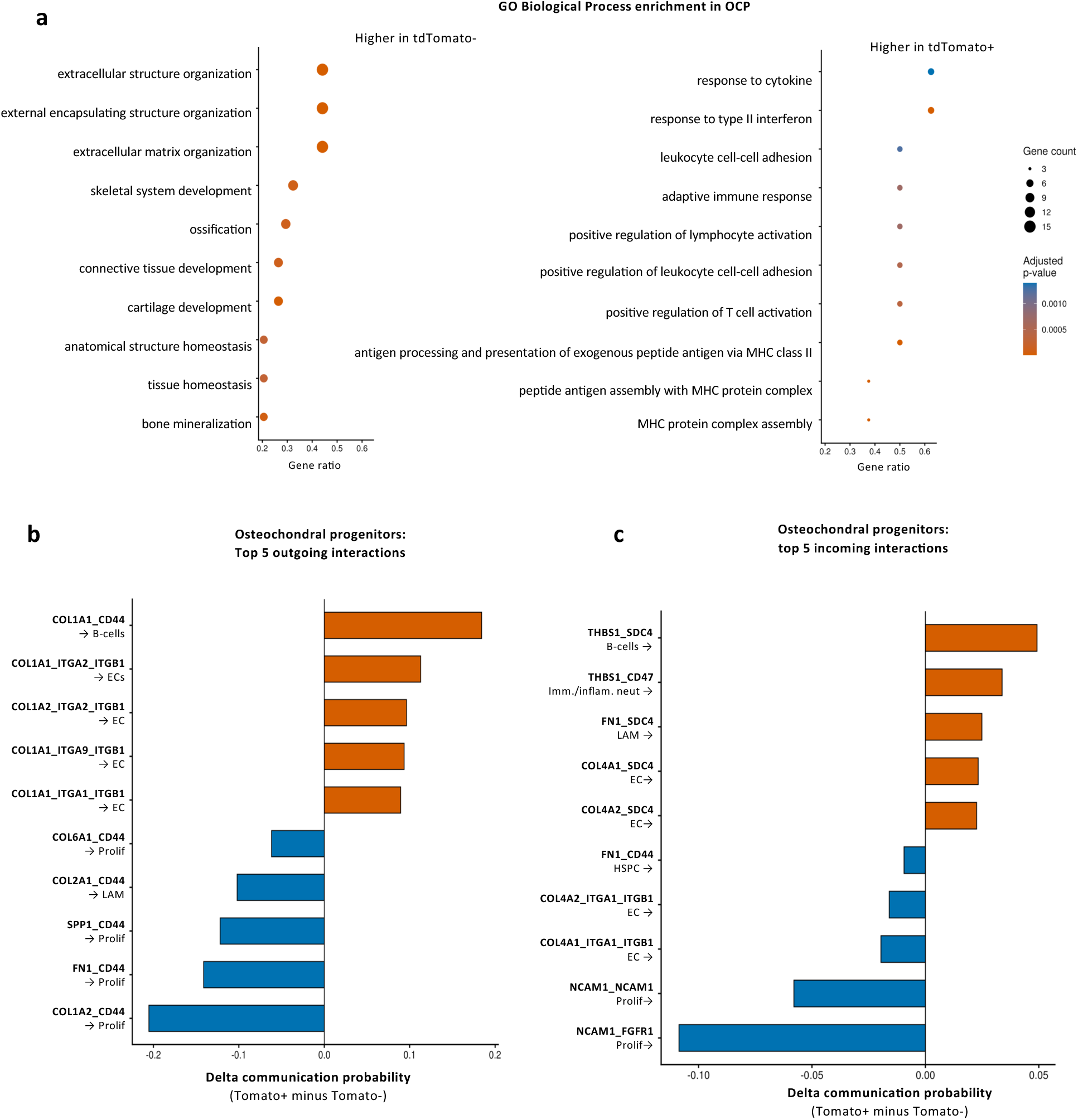
Pathway and predicted signaling differences in tdTomato+ versus tdTomato− osteochondral progenitors. **a.** Gene Ontology Biological Process over-representation analysis was performed separately on genes significantly higher in tdTomato− and tdTomato+ osteochondral progenitors from control fracture calluses. Each point represents an enriched biological process. The x-axis indicates the GeneRatio, representing the proportion of input differentially expressed genes associated with each term; dot size indicates the number of contributing genes, and dot color represents the Benjamini–Hochberg-adjusted *P* value. **b,c.** CellChat analysis was used to compare predicted ligand–receptor communication involving tdTomato+ and tdTomato− osteochondral progenitors in control fracture calluses. **c.** Selected outgoing interactions from osteochondral progenitors to other annotated cell populations. **d.** Selected incoming interactions from other cell populations to osteochondral progenitors. Bars show the difference in predicted communication probability between tdTomato+ and tdTomato− osteochondral progenitors (tdTomato+ minus tdTomato−). Positive values (orange) indicate stronger predicted communication involving tdTomato+ osteochondral progenitors, whereas negative values (blue) indicate stronger predicted communication involving tdTomato− osteochondral progenitors. Interaction labels denote the ligand–receptor pair and interacting partner population.

**Figure S8.**
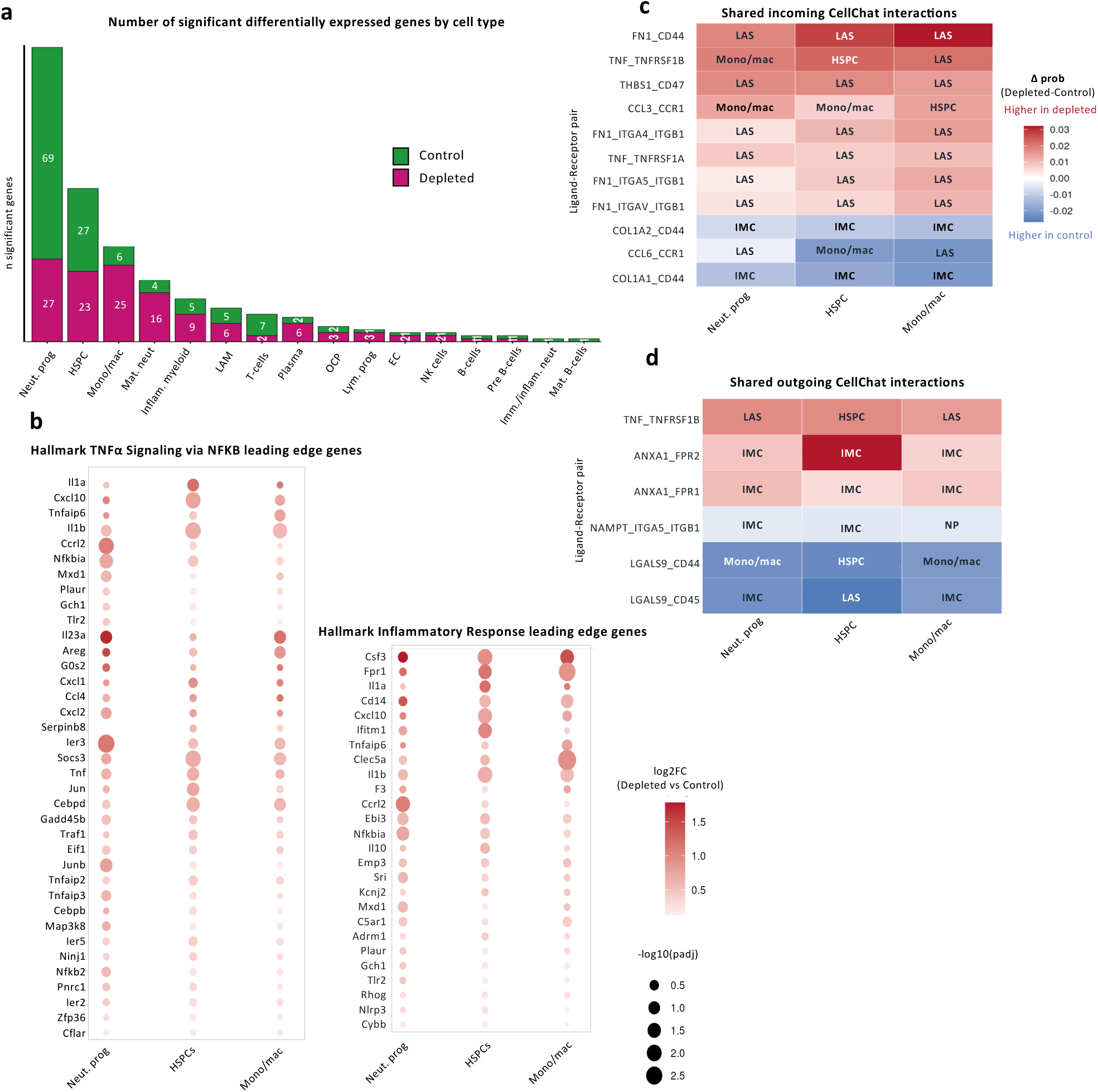
Inflammatory gene programs and predicted cell-cell communication following Cx3cr1-lineage depletion. **a.** Pseudobulk differential expression analysis was performed independently for each annotated cell type in the full fracture-callus dataset (Control, n = 3 mice; Depleted, n = 2 mice). For each cell type, raw gene counts were summed across cells within each mouse, such that each mouse represented one biological replicate. Genes were retained for analysis if they had at least 10 counts in at least two pseudobulk samples. Differential expression between depleted and control mice was assessed using DESeq2 with a Wald test (Depleted vs. Control contrast). Genes with a Benjamini–Hochberg-adjusted *P* value < 0.05 were considered significant. Bars indicate the number of significant genes with higher expression in depleted mice (magenta) or control mice (green), based on the direction of the DESeq2 log2 fold change. Cell types are ordered by the total number of significant differentially expressed genes. Cell types with no significant differentially expressed genes are not shown. **b.** Leading-edge genes from Gene Set Enrichment Analysis of the Hallmark TNFα signaling via NFκB and Hallmark Inflammatory Response pathways are shown for neutrophil progenitors, hematopoietic stem/progenitor cells, and monocytes/macrophages. Rows represent genes contributing to the leading edge of each enriched pathway and columns represent cell populations. Dot color indicates log2 fold change in depleted relative to control mice, with darker red corresponding to greater expression in depleted samples. Dot size represents −log10 of the Benjamini–Hochberg-adjusted *P* value, with larger dots indicating stronger statistical support. **c,d.** CellChat analysis was used to compare predicted ligand–receptor communication involving neutrophil progenitors, hematopoietic stem/progenitor cells, and monocytes/macrophages between depleted and control fracture calluses. **c.** Selected incoming interactions to the indicated populations. **d.** Selected outgoing interactions from these populations. Rows represent individual ligand–receptor pairs, and text within each tile indicates the interacting partner cell population. Color represents the difference in predicted communication probability between depleted and control samples, with red indicating stronger predicted communication in depleted calluses and blue indicating stronger predicted communication in controls.

**Table S1.** Experimental cohort specifications for functional depletion experiments. **a.** Mouse cohort for 14 dpf. **b.** Mouse cohort for 21 dpf. DTx – Diphtheria toxin; M – male; F – female; WT – wild type; 4OHT yes/no – E9.5 4-Hydroxytamoxifen induction.

| **a** |  |  |  |  |  |
| **14 dpf Sample** | **Treatment** | **Condition** | **Sex** | **Genotype** | **4OHT** |
|---|---|---|---|---|---|
| 1 | None | Control | F | Cx3cr1 cre ER /+ : R26<sup>LSL-tdTomato / LSL-DTR</sup> | No |
| 2 | None | Control | F | Cx3cr1 cre ER /+ : R26<sup>LSL-tdTomato / LSL-DTR</sup> | No |
| 3 | None | Control | F | Cx3cr1 cre ER /+ : R26<sup>LSL-tdTomato / LSL-DTR</sup> | No |
| 4 | None | Control | M | Cx3cr1 cre ER /+ : R26<sup>LSL-tdTomato / LSL-DTR</sup> | No |
| 5 | None | Control | M | Cx3cr1 cre ER /+ : R26<sup>LSL-tdTomato / LSL-DTR</sup> | No |
| 6 | Saline | Control | F | Cx3cr1 cre ER /+ : R26<sup>LSL-tdTomato / LSL-DTR</sup> | Yes |
| 7 | Saline | Control | F | Cx3cr1 cre ER /+ : R26<sup>LSL-DTR /+</sup> | Yes |
| 8 | Saline | Control | F | Cx3cr1 cre ER /+ : R26<sup>LSL-DTR /+</sup> | Yes |
| 9 | Saline | Control | F | R26<sup>LSL-tdTomato / LSL-DTR</sup> | Yes |
| 10 | Saline | Control | F | R26<sup>LSL-tdTomato / LSL-DTR</sup> | Yes |
| 11 | Saline | Control | F | R26<sup>LSL-tdTomato / LSL-DTR</sup> | Yes |
| 12 | DTx | Control | M | WT | No |
| 13 | DTx | Control | M | Cx3cr1 cre ER /+ : R26<sup>LSL-DTR /+</sup> | No |
| 14 | DTx | Depleted | M | Cx3cr1 cre ER /+ : R26<sup>LSL-DTR /+</sup> | Yes |
| 15 | DTx | Depleted | M | Cx3cr1 cre ER /+ : R26<sup>LSL-DTR /+</sup> | Yes |
| 16 | DTx | Depleted | M | Cx3cr1 cre ER /+ : R26<sup>LSL-DTR /+</sup> | Yes |
| 17 | DTx | Depleted | F | Cx3cr1 cre ER /+ : R26<sup>LSL-DTR /+</sup> | Yes |
| 18 | DTx | Depleted | F | Cx3cr1 cre ER /+ : R26<sup>LSL-DTR /+</sup> | Yes |
| 19 | DTx | Depleted | F | Cx3cr1 cre ER /+ : R26<sup>LSL-DTR /+</sup> | Yes |
| 20 | DTx | Depleted | F | Cx3cr1 cre ER /+ : R26<sup>LSL-DTR /+</sup> | Yes |
| 21 | DTx | Depleted | F | Cx3cr1 cre ER /+ : R26<sup>LSL-DTR /+</sup> | Yes |
| 22 | DTx | Depleted | F | Cx3cr1 cre ER /+ : R26<sup>LSL-DTR /+</sup> | Yes |
| 23 | DTx | Depleted | F | Cx3cr1 cre ER /+ : R26<sup>LSL-DTR /+</sup> | Yes |
| **b** |  |  |  |  |  |
| **21 dpf Sample** | **Treatment** | **Condition** | **Sex** | **Genotype** | **4OHT** |
| 1 | DTx | Control | M | Cx3cr1 cre ER /+ : R26<sup>LSL-DTR /+</sup> | No |
| 2 | DTx | Control | M | Cx3cr1 cre ER /+ : R26<sup>LSL-DTR /+</sup> | No |
| 3 | DTx | Control | M | Cx3cr1 cre ER /+ : R26<sup>LSL-DTR /+</sup> | No |
| 4 | DTx | Control | M | Cx3cr1 cre ER /+ : R26<sup>LSL-DTR /+</sup> | No |
| 5 | DTx | Control | M | Cx3cr1 cre ER /+ : R26<sup>LSL-tdTomato / LSL-DTR</sup> | No |
| 6 | DTx | Control | M | Cx3cr1 cre ER /+ : R26<sup>LSL-tdTomato / LSL-DTR</sup> | No |
| 7 | DTx | Control | M | Cx3cr1 cre ER /+ : R26<sup>LSL-tdTomato / LSL-DTR</sup> | No |
| 8 | DTx | Control | M | Cx3cr1 cre ER /+ : R26<sup>LSL-tdTomato / LSL-DTR</sup> | No |
| 9 | DTx | Depleted | M | Cx3cr1 cre ER /+ : R26<sup>LSL-DTR /+</sup> | Yes |
| 10 | DTx | Depleted | M | Cx3cr1 cre ER /+ : R26<sup>LSL-DTR /+</sup> | Yes |
| 11 | DTx | Depleted | M | Cx3cr1 cre ER /+ : R26<sup>LSL-DTR /+</sup> | Yes |
| 12 | DTx | Depleted | M | Cx3cr1 cre ER /+ : R26<sup>LSL-DTR /+</sup> | Yes |
| 13 | DTx | Depleted | M | Cx3cr1 cre ER /+ : R26<sup>LSL-DTR /+</sup> | Yes |
| 14 | DTx | Depleted | M | Cx3cr1 cre ER /+ : R26<sup>LSL-DTR /+</sup> | Yes |

**Table S2.**
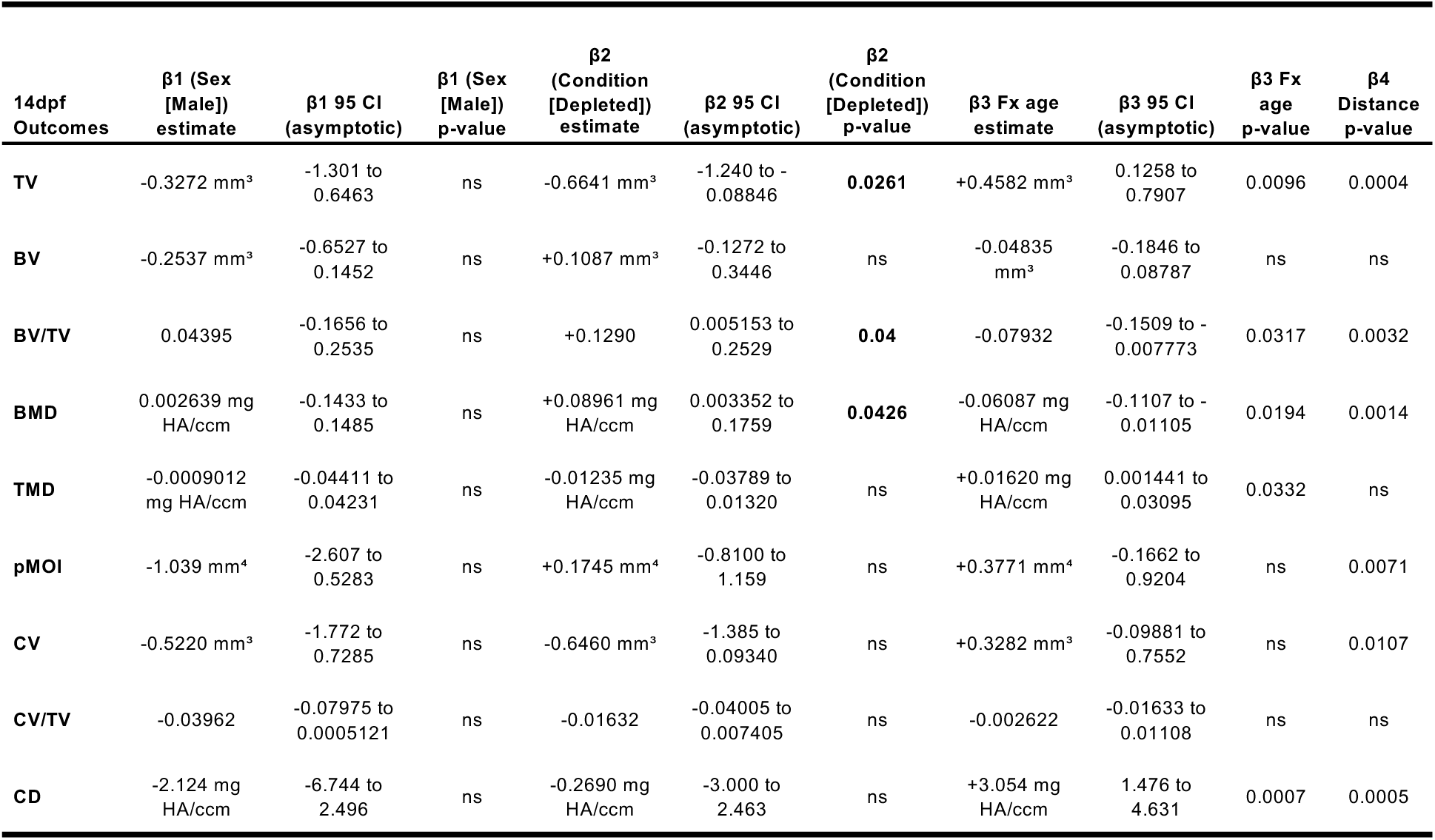
Linear mixed-model covariate estimates for 14 dpf micro-CT outcomes. Analysis includes sex, condition (Depleted vs. Control), fracture age, and distance from fracture site. β estimates, 95 confidence intervals (CI), and p-values from the model fit for each 14 dpf outcome. ns = not significant (p ≥ 0.05). Bolded p-values in the β2 (Condition) column indicate a significant effect of depletion after adjusting for sex, fracture age, and distance from fracture site.

**Table S3.** SoupX evaluation for tdTomato transcript contamination. Ambient RNA contamination was estimated per library using *SoupX.* ρ = estimated fraction of contaminating (ambient) transcripts; ρ interval = 95 confidence interval on the estimate; Number of flips = cells whose tdTomato classification changed after correction (0 across all libraries, indicating no reclassification was warranted).

| **Library** | **Estimated contamination fraction (ρ)** | **ρ interval** | **Number of flips** |
|---|---|---|---|
| D14_Tomato_Control_1 | 0.011 | 0.010–0.028 | 0 |
| D14_Tomato_Control_2 | 0.017 | 0.010–0.053 | 0 |
| D14_Tomato_Control_3 | 0.018 | 0.010–0.056 | 0 |
| D14_Tomato_Depleted_1 | 0.014 | 0.010–0.072 | 0 |
| D14_Tomato_Depleted_2 | 0.016 | 0.010–0.038 | 0 |

**Table S4.** Per mouse tdTomato+ subcluster composition percentages for each annotated cluster. Data representant cell percentages among the 14 tdTomato+ annotated subclusters from the three control biological replicates.

| **Subcluster** | **Mouse 1** | **Mouse 2** | **Mouse 3** |
|---|---|---|---|
| B-cells | 32.7 | 13.7 | 29.4 |
| Mat./act. neut | 21.5 | 30.2 | 24.1 |
| Mac | 14.2 | 15.5 | 12.2 |
| Imm. neut | 7.3 | 12.9 | 9.7 |
| NK/T-cells | 7.3 | 6.8 | 6.1 |
| Plasm. DCs | 3.2 | 2.8 | 4.1 |
| Neut. prog | 2.4 | 4.7 | 2.5 |
| Cycling | 2.5 | 4.7 | 2.2 |
| Pre B-cells | 2.9 | 2.6 | 3.4 |
| Baso | 2.9 | 2.7 | 3.0 |
| HSPC | 1.8 | 1.5 | 1.0 |
| Osc/strom. cells | 0.8 | 0.6 | 1.0 |
| EC | 0.5 | 1.0 | 0.6 |
| Plasma | 0.2 | 0.3 | 0.6 |

**Table S5.** Cell-type composition differences according to tdTomato transcript detection status in control fracture calluses. Cell-type proportions were compared between cells with detectable (tdTomato+) and undetectable (tdTomato−) tdTomato transcript within the three control biological replicates using Propeller. Proportions were logit-transformed and compared using moderated *t*-tests with robust empirical Bayes estimation while accounting for the paired tdTomato+ and tdTomato− measurements derived from the same mice. Values shown for tdTomato− and tdTomato+ represent the mean percentage of cells assigned to each population within the corresponding compartment. Fold change was calculated as the mean tdTomato+ proportion divided by the mean tdTomato− proportion. *P* values are nominal, and FDR values represent Benjamini–Hochberg correction across cell-type comparisons. Bold values indicate FDR < 0.05.

| **Cell type** | **tdTomato−<br>(mean of cells)** | **tdTomato+<br>(mean of cells)** | **Fold change** | **t** | **P value** | **FDR** |
|---|---|---|---|---|---|---|
| OCP | 0.47 | 1.34 | 2.83 | 11.12 | **1.25 × 10<sup>−6</sup>** | **1.61 × 10<sup>−5</sup>** |
| Baso | 1.14 | 3.09 | 2.72 | 10.25 | **2.50 × 10<sup>−6</sup>** | **1.61 × 10<sup>−5</sup>** |
| HSPC | 4.75 | 11.72 | 2.47 | 10.17 | **2.68 × 10<sup>−6</sup>** | **1.61 × 10<sup>−5</sup>** |
| Plasma | 0.28 | 0.72 | 2.56 | 9.34 | **5.52 × 10<sup>−6</sup>** | **2.48 × 10<sup>−5</sup>** |
| EC | 0.17 | 0.78 | 4.47 | 11.23 | **9.23 × 10<sup>−6</sup>** | **3.32 × 10<sup>−5</sup>** |
| Mat. B-cells | 9.95 | 5.68 | 0.57 | -6.67 | **8.36 × 10<sup>−5</sup>** | **2.51 × 10<sup>−4</sup>** |
| Lym. prog | 13.55 | 9.21 | 0.68 | -4.76 | **9.76 × 10<sup>−4</sup>** | **0.0025** |
| Inflamm. myeloid | 15.70 | 10.49 | 0.67 | -4.66 | **0.0011** | **0.0025** |
| T-cells | 2.56 | 3.73 | 1.46 | 4.19 | **0.0022** | **0.0045** |
| Neut. prog. | 5.25 | 8.04 | 1.53 | 4.06 | **0.0027** | **0.0049** |
| Imm./inflam. neut | 1.47 | 2.19 | 1.49 | 3.86 | **0.0037** | **0.0059** |
| Mono/mac | 10.28 | 14.20 | 1.38 | 3.82 | **0.0040** | **0.0059** |
| Mat. neut | 18.43 | 14.66 | 0.80 | -2.94 | **0.0162** | **0.0224** |
| Prolif | 0.82 | 0.08 | 0.09 | -3.96 | 0.0443 | 0.0570 |
| NK cells | 2.54 | 3.00 | 1.19 | 1.65 | 0.1320 | 0.1580 |
| Pre B-cells | 4.84 | 4.29 | 0.89 | -1.19 | 0.2630 | 0.2960 |
| B-cells | 4.45 | 3.59 | 0.81 | -0.78 | 0.4750 | 0.5020 |
| LAM | 3.36 | 3.17 | 0.94 | -0.46 | 0.6590 | 0.6590 |

**Table S6.** Top differentially expressed genes between tdTomato+ and tdTomato− osteochondral progenitors in control fracture calluses. Pseudobulk differential expression analysis was performed using DESeq2 on osteochondral progenitors from the three control biological replicates, with raw counts aggregated by mouse and tdTomato detection status and using a paired design (∼ sample_id + tomato_status). Genes are grouped according to direction of differential expression and ranked within each group by Benjamini–Hochberg-adjusted *P* value. Positive log2 fold-change values indicate higher expression in tdTomato+ cells, whereas negative values indicate higher expression in tdTomato− cells. Eight genes met the significance threshold in the tdTomato+ direction and are shown in full; 31 genes met the significance threshold in the tdTomato− direction, of which the 10 most significant by adjusted *P* value are shown. Base mean indicates mean normalized expression across pseudobulk samples, lfcSE indicates the standard error of the estimated log2 fold change, and the statistic represents the DESeq2 Wald test statistic. Nominal *P* values are derived from the Wald test, and adjusted *P* values reflect Benjamini–Hochberg correction for multiple testing.

| **Gene** | **Base mean** | **log<sub>2</sub>FC** | **lfcSE** | **Statistic** | **P value** | **Adjusted P value** | **Direction** |
|---|---|---|---|---|---|---|---|
| *H2-Aa* | 101.9 | 3.25 | 0.45 | 7.28 | 3.45 × 10<sup>−13</sup> | 7.62 × 10<sup>−10</sup> | Tomato+ |
| *Ccl4* | 46.9 | 3.29 | 0.57 | 5.74 | 9.31 × 10<sup>−9</sup> | 7.72 × 10<sup>−6</sup> | Tomato+ |
| *Cd74* | 134.2 | 2.66 | 0.46 | 5.74 | 9.33 × 10<sup>−9</sup> | 7.72 × 10<sup>−6</sup> | Tomato+ |
| *H2-Eb1* | 64.6 | 2.89 | 0.53 | 5.45 | 5.03 × 10<sup>−8</sup> | 3.33 × 10<sup>−5</sup> | Tomato+ |
| *H2-Ab1* | 76.5 | 2.91 | 0.57 | 5.07 | 3.96 × 10<sup>−7</sup> | 2.02 × 10<sup>−4</sup> | Tomato+ |
| *Bglap* | 3080.7 | 1.33 | 0.31 | 4.35 | 1.37 × 10<sup>−5</sup> | 0.0038 | Tomato+ |
| *Bglap2* | 1054.1 | 1.29 | 0.31 | 4.17 | 3.03 × 10<sup>−5</sup> | 0.0074 | Tomato+ |
| *Serpinf1* | 655.7 | 0.94 | 0.26 | 3.63 | 2.84 × 10<sup>−4</sup> | 0.0438 | Tomato+ |
| *Ccn2* | 322.3 | -2.71 | 0.35 | -7.84 | 4.69 × 10<sup>−15</sup> | 3.11 × 10<sup>−11</sup> | Tomato- |
| *F13a1* | 163.5 | -4.10 | 0.55 | -7.49 | 7.06 × 10<sup>−14</sup> | 2.34 × 10<sup>−10</sup> | Tomato- |
| *Cst3* | 1858.2 | -1.92 | 0.28 | -6.84 | 7.92 × 10<sup>−12</sup> | 1.04 × 10<sup>−8</sup> | Tomato- |
| *Cxcl12* | 244.4 | -2.23 | 0.33 | -6.82 | 9.40 × 10<sup>−12</sup> | 1.04 × 10<sup>−8</sup> | Tomato- |
| *Nt5e* | 94.7 | -2.56 | 0.46 | -5.52 | 3.30 × 10<sup>−8</sup> | 2.43 × 10<sup>−5</sup> | Tomato- |
| *Enpp1* | 88.0 | -2.12 | 0.40 | -5.29 | 1.22 × 10<sup>−7</sup> | 7.32 × 10<sup>−5</sup> | Tomato- |
| *Col10a1* | 4219.7 | -7.01 | 1.37 | -5.12 | 3.00 × 10<sup>−7</sup> | 1.65 × 10<sup>−4</sup> | Tomato- |
| *Aldh1a3* | 32.3 | -3.58 | 0.74 | -4.82 | 1.42 × 10<sup>−6</sup> | 6.27 × 10<sup>−4</sup> | Tomato- |
| *Acan* | 905.2 | -1.94 | 0.40 | -4.83 | 1.38 × 10<sup>−6</sup> | 6.27 × 10<sup>−4</sup> | Tomato- |
| *Anxa8* | 39.0 | -2.87 | 0.61 | -4.69 | 2.77 × 10<sup>−6</sup> | 0.0011 | Tomato- |

**Table S7.** Differential outgoing and incoming CellChat signaling for osteochondral progenitors according to tdTomato status. a. Outgoing pathway-level signaling differences. **b.** Incoming pathway-level signaling differences. Both pathway-level analyses are for the osteochondral progenitor cell population and are summarized by the strongest significant ligand–receptor pair contributing to each pathway in control fracture calluses at 14 dpf. Separate CellChat networks were constructed from tdTomato+ and tdTomato− cells across all annotated populations (n = 3 control mice). Prob(tdTomato+) and Prob(tdTomato−) indicate the CellChat-inferred communication probability for the displayed ligand–receptor interaction in the corresponding network. CellChat P(tdTomato+) and CellChat P(tdTomato−) are unadjusted permutation-test P values generated by CellChat using 100 permutations. Direction indicates whether the displayed interaction showed greater predicted communication probability in the tdTomato+ or tdTomato− network. Values represent computationally inferred signaling rather than direct measurements of ligand–receptor activity.

| **a** |  |  |  |  |  |  |  |
| **Outgoing pathway** | **L-R pair** | **Receiver** | **Prob Tomato+** | **Prob Tomato−** | **CellChat P Tomato+** | **CellChat P Tomato−** | **Direction** |
|---|---|---|---|---|---|---|---|
| BSP | *IBSP_ITGAV_ITGB5* | LAM | 0.0237 | 0.0000 | <0.001 | 1.000 | Tomato+ |
| MIF | *MIF_CD74_CD44* | B-cells | 0.0486 | 0.0284 | <0.001 | <0.001 | Tomato+ |
| CD200 | *CD200_CD200R3* | Baso | 0.0654 | 0.0458 | <0.001 | <0.001 | Tomato+ |
| ANNEXIN | *ANXA1_FPR2* | B-cells | 0.0226 | 0.0059 | <0.001 | 0.950 | Tomato+ |
| APP | *APP_CD74* | HSPC | 0.0263 | 0.0106 | 0.010 | 0.980 | Tomato+ |
| SEMA3 | *SEMA3D_NRP1_PLXNA2* | EC | 0.0224 | 0.0074 | <0.001 | <0.001 | Tomato+ |
| ncWNT | *WNT5A_MCAM* | EC | 0.0046 | 0.0000 | <0.001 | 1.000 | Tomato+ |
| COLLAGEN | *COL1A2_CD44* | Prolif | 0.0000 | 0.2053 | <0.001 | <0.001 | Tomato- |
| FN1 | *FN1_CD44* | Prolif | 0.0000 | 0.1412 | <0.001 | <0.001 | Tomato- |
| SPP1 | *SPP1_CD44* | Prolif | 0.0000 | 0.1218 | <0.001 | <0.001 | Tomato- |
| NCAM | *NCAM1_NCAM1* | Prolif | 0.0000 | 0.0580 | <0.001 | <0.001 | Tomato- |
| THBS | *THBS1_CD47* | Prolif | 0.0000 | 0.0564 | 0.140 | 0.010 | Tomato- |
| LAMININ | *LAMB2_CD44* | Prolif | 0.0000 | 0.0185 | <0.001 | <0.001 | Tomato- |
| CHAD | *CHAD_ITGA2_ITGB1* | NK cells | 0.0011 | 0.0142 | <0.001 | <0.001 | Tomato- |
| **b** |  |  |  |  |  |  |  |
| **Incoming pathway** | **L-R pair** | **Sender** | **Prob Tomato+** | **Prob Tomato−** | **CellChat P Tomato+** | **CellChat P Tomato−** | **Direction** |
| THBS | *THBS1_SDC4* | Imm./inflam. neut | 0.0837 | 0.0381 | <0.001 | <0.001 | Tomato+ |
| FN1 | *FN1_SDC4* | LAM | 0.0392 | 0.0143 | <0.001 | <0.001 | Tomato+ |
| COLLAGEN | *COL4A1_SDC4* | EC | 0.0952 | 0.0719 | <0.001 | <0.001 | Tomato+ |
| PARs | *CTSG_PARD3* | Baso | 0.0241 | 0.0066 | <0.001 | <0.001 | Tomato+ |
| HSPG | *HSPG2_DAG1* | EC | 0.0341 | 0.0204 | <0.001 | <0.001 | Tomato+ |
| TNF | *TNF_TNFRSF1A* | Inflam. myeloid | 0.0126 | 0.0020 | <0.001 | <0.001 | Tomato+ |
| SEMA4 | *SEMA4D_PLXNB2* | Inflam. myeloid | 0.0220 | 0.0157 | <0.001 | <0.001 | Tomato+ |
| NCAM | *NCAM1_FGFR1* | Prolif | 0.0000 | 0.1086 | <0.001 | <0.001 | Tomato- |
| OSM | *OSM_OSMR_IL6ST* | Baso | 0.0080 | 0.0140 | <0.001 | <0.001 | Tomato- |
| PTPRM | *PTPRM_PTPRM* | EC | 0.0793 | 0.0838 | <0.001 | <0.001 | Tomato- |
| LAMININ | *LAMC1_CD44* | Mat. B-cells | 0.0000 | 0.0043 | 1.000 | <0.001 | Tomato- |
| VCAM | *ITGA4_ITGB1_VCAM1* | Mono/mac | 0.0000 | 0.0042 | 1.000 | <0.001 | Tomato- |
| GALECTIN | *LGALS9_CD44* | Pre B-cells | 0.0251 | 0.0273 | <0.001 | <0.001 | Tomato- |
| MIF | *MIF_ACKR3* | T-cells | 0.0007 | 0.0027 | <0.001 | <0.001 | Tomato- |

**Table S8.**
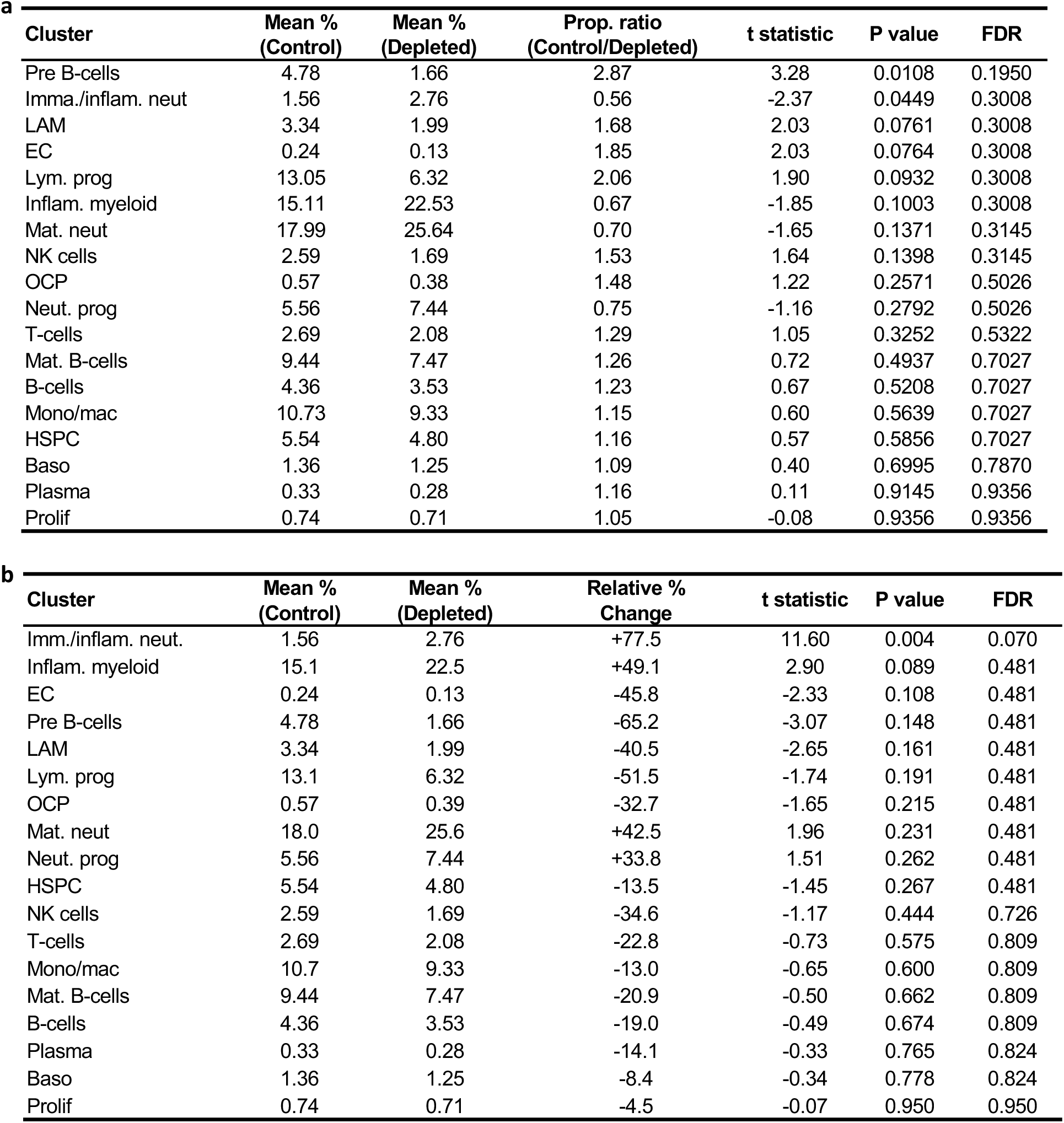
Cell-type composition differences between control and Cx3cr1-lineage-depleted fracture calluses. a. Cell-type proportions were compared between control (n = 3 mice) and depleted (n = 2 mice) 14 dpf fracture calluses using Propeller with logit-transformed proportions, moderated *t*-tests, and robust empirical Bayes estimation. Mean values represent the percentage of recovered cells assigned to each population within each condition. Proportion ratio was calculated as the mean Control proportion divided by the mean Depleted proportion; values >1 therefore indicate greater relative representation in control calluses, whereas values <1 indicate greater relative representation in depleted calluses. Positive *t* statistics similarly indicate greater representation in control and negative values indicate greater representation in depleted samples. *P* values are nominal, and FDR values represent Benjamini–Hochberg correction across cell-type comparisons. No cell population reached FDR < 0.05. **b.** Two-sample unpaired *t*-tests were performed on the percentage of total recovered callus cells assigned to each annotated population in control (n = 3 mice) and depleted (n = 2 mice) samples at 14 dpf. Relative change was calculated as [(mean Depleted − mean Control) / mean Control] × 100; positive values indicate greater relative representation in depleted calluses, whereas negative values indicate lower relative representation. Positive *t* statistics similarly indicate greater representation in depleted samples and negative values indicate greater representation in controls. *P* values are nominal, and FDR values represent Benjamini–Hochberg correction. No population reached FDR < 0.05.

| **a** |  |  |  |  |  |  |
| **Cluster** | **Mean % (Control)** | **Mean % (Depleted)** | **Prop. ratio (Control/Depleted)** | **t statistic** | **P value** | **FDR** |
|---|---|---|---|---|---|---|
| Pre B-cells | 4.78 | 1.66 | 2.87 | 3.28 | 0.0108 | 0.1950 |
| Imma./inflam. neut | 1.56 | 2.76 | 0.56 | -2.37 | 0.0449 | 0.3008 |
| LAM | 3.34 | 1.99 | 1.68 | 2.03 | 0.0761 | 0.3008 |
| EC | 0.24 | 0.13 | 1.85 | 2.03 | 0.0764 | 0.3008 |
| Lym. prog | 13.05 | 6.32 | 2.06 | 1.90 | 0.0932 | 0.3008 |
| Inflam. myeloid | 15.11 | 22.53 | 0.67 | -1.85 | 0.1003 | 0.3008 |
| Mat. neut | 17.99 | 25.64 | 0.70 | -1.65 | 0.1371 | 0.3145 |
| NK cells | 2.59 | 1.69 | 1.53 | 1.64 | 0.1398 | 0.3145 |
| OCP | 0.57 | 0.38 | 1.48 | 1.22 | 0.2571 | 0.5026 |
| Neut. prog | 5.56 | 7.44 | 0.75 | -1.16 | 0.2792 | 0.5026 |
| T-cells | 2.69 | 2.08 | 1.29 | 1.05 | 0.3252 | 0.5322 |
| Mat. B-cells | 9.44 | 7.47 | 1.26 | 0.72 | 0.4937 | 0.7027 |
| B-cells | 4.36 | 3.53 | 1.23 | 0.67 | 0.5208 | 0.7027 |
| Mono/mac | 10.73 | 9.33 | 1.15 | 0.60 | 0.5639 | 0.7027 |
| HSPC | 5.54 | 4.80 | 1.16 | 0.57 | 0.5856 | 0.7027 |
| Baso | 1.36 | 1.25 | 1.09 | 0.40 | 0.6995 | 0.7870 |
| Plasma | 0.33 | 0.28 | 1.16 | 0.11 | 0.9145 | 0.9356 |
| Prolif | 0.74 | 0.71 | 1.05 | -0.08 | 0.9356 | 0.9356 |
| **b** |  |  |  |  |  |  |
| **Cluster** | **Mean % (Control)** | **Mean % (Depleted)** | **Relative % Change** | **t statistic** | **P value** | **FDR** |
| Imm./inflam. neut. | 1.56 | 2.76 | +77.5 | 11.60 | 0.004 | 0.070 |
| Inflam. myeloid | 15.1 | 22.5 | +49.1 | 2.90 | 0.089 | 0.481 |
| EC | 0.24 | 0.13 | -45.8 | -2.33 | 0.108 | 0.481 |
| Pre B-cells | 4.78 | 1.66 | -65.2 | -3.07 | 0.148 | 0.481 |
| LAM | 3.34 | 1.99 | -40.5 | -2.65 | 0.161 | 0.481 |
| Lym. prog | 13.1 | 6.32 | -51.5 | -1.74 | 0.191 | 0.481 |
| OCP | 0.57 | 0.39 | -32.7 | -1.65 | 0.215 | 0.481 |
| Mat. neut | 18.0 | 25.6 | +42.5 | 1.96 | 0.231 | 0.481 |
| Neut. prog | 5.56 | 7.44 | +33.8 | 1.51 | 0.262 | 0.481 |
| HSPC | 5.54 | 4.80 | -13.5 | -1.45 | 0.267 | 0.481 |
| NK cells | 2.59 | 1.69 | -34.6 | -1.17 | 0.444 | 0.726 |
| T-cells | 2.69 | 2.08 | -22.8 | -0.73 | 0.575 | 0.809 |
| Mono/mac | 10.7 | 9.33 | -13.0 | -0.65 | 0.600 | 0.809 |
| Mat. B-cells | 9.44 | 7.47 | -20.9 | -0.50 | 0.662 | 0.809 |
| B-cells | 4.36 | 3.53 | -19.0 | -0.49 | 0.674 | 0.809 |
| Plasma | 0.33 | 0.28 | -14.1 | -0.33 | 0.765 | 0.824 |
| Baso | 1.36 | 1.25 | -8.4 | -0.34 | 0.778 | 0.824 |
| Prolif | 0.74 | 0.71 | -4.5 | -0.07 | 0.950 | 0.950 |

**Table S9.**
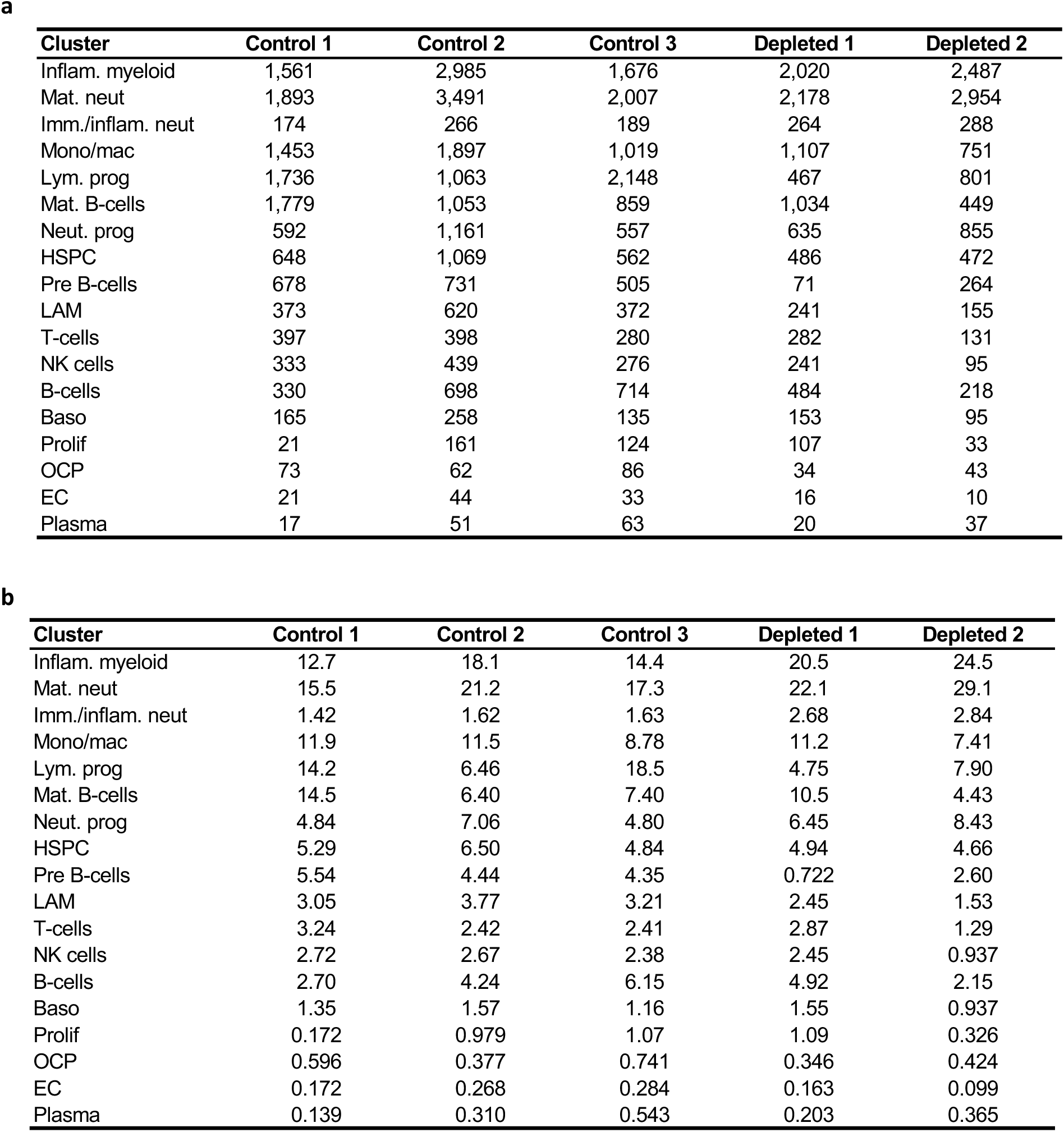
Cell counts and percentage by annotated population and biological replicate in the 14 dpf fracture callus single-cell RNA-sequencing dataset. a. Values indicate the number of cells from each biological replicate retained in the final analyzed single-cell RNA-sequencing dataset and assigned to each annotated cell population. Control samples contained 12,244, 16,447, and 11,605 cells, respectively, and depleted samples contained 9,840 and 10,138 cells, respectively. These values represent recovered and quality-controlled single-cell transcriptomes and should not be interpreted as absolute cell abundances within the fracture callus. Relative cell-type composition was therefore calculated independently within each mouse for downstream compositional comparisons. **b.** Values indicate the percentage of quality-controlled cells from each biological replicate assigned to each annotated cell population. Percentages were calculated independently within each mouse using the total number of cells retained from that mouse as the denominator. These per-mouse proportions were used for downstream comparisons of cellular composition between control and depleted fracture calluses. Values represent relative composition of recovered single-cell transcriptomes and should not be interpreted as absolute cell abundance within the fracture callus.

| **a** |  |  |  |  |  |
| **Cluster** | **Control 1** | **Control 2** | **Control 3** | **Depleted 1** | **Depleted 2** |
|---|---|---|---|---|---|
| Inflam. myeloid | 1,561 | 2,985 | 1,676 | 2,020 | 2,487 |
| Mat. neut | 1,893 | 3,491 | 2,007 | 2,178 | 2,954 |
| Imm./inflam. neut | 174 | 266 | 189 | 264 | 288 |
| Mono/mac | 1,453 | 1,897 | 1,019 | 1,107 | 751 |
| Lym. prog | 1,736 | 1,063 | 2,148 | 467 | 801 |
| Mat. B-cells | 1,779 | 1,053 | 859 | 1,034 | 449 |
| Neut. prog | 592 | 1,161 | 557 | 635 | 855 |
| HSPC | 648 | 1,069 | 562 | 486 | 472 |
| Pre B-cells | 678 | 731 | 505 | 71 | 264 |
| LAM | 373 | 620 | 372 | 241 | 155 |
| T-cells | 397 | 398 | 280 | 282 | 131 |
| NK cells | 333 | 439 | 276 | 241 | 95 |
| B-cells | 330 | 698 | 714 | 484 | 218 |
| Baso | 165 | 258 | 135 | 153 | 95 |
| Prolif | 21 | 161 | 124 | 107 | 33 |
| OCP | 73 | 62 | 86 | 34 | 43 |
| EC | 21 | 44 | 33 | 16 | 10 |
| Plasma | 17 | 51 | 63 | 20 | 37 |
| **b** |  |  |  |  |  |
| **Cluster** | **Control 1** | **Control 2** | **Control 3** | **Depleted 1** | **Depleted 2** |
| Inflam. myeloid | 12.7 | 18.1 | 14.4 | 20.5 | 24.5 |
| Mat. neut | 15.5 | 21.2 | 17.3 | 22.1 | 29.1 |
| Imm./inflam. neut | 1.42 | 1.62 | 1.63 | 2.68 | 2.84 |
| Mono/mac | 11.9 | 11.5 | 8.78 | 11.2 | 7.41 |
| Lym. prog | 14.2 | 6.46 | 18.5 | 4.75 | 7.90 |
| Mat. B-cells | 14.5 | 6.40 | 7.40 | 10.5 | 4.43 |
| Neut. prog | 4.84 | 7.06 | 4.80 | 6.45 | 8.43 |
| HSPC | 5.29 | 6.50 | 4.84 | 4.94 | 4.66 |
| Pre B-cells | 5.54 | 4.44 | 4.35 | 0.722 | 2.60 |
| LAM | 3.05 | 3.77 | 3.21 | 2.45 | 1.53 |
| T-cells | 3.24 | 2.42 | 2.41 | 2.87 | 1.29 |
| NK cells | 2.72 | 2.67 | 2.38 | 2.45 | 0.937 |
| B-cells | 2.70 | 4.24 | 6.15 | 4.92 | 2.15 |
| Baso | 1.35 | 1.57 | 1.16 | 1.55 | 0.937 |
| Prolif | 0.172 | 0.979 | 1.07 | 1.09 | 0.326 |
| OCP | 0.596 | 0.377 | 0.741 | 0.346 | 0.424 |
| EC | 0.172 | 0.268 | 0.284 | 0.163 | 0.099 |
| Plasma | 0.139 | 0.310 | 0.543 | 0.203 | 0.365 |

**Table S10.** Per-mouse HSPC lymphoid- and myeloid-associated transcriptional signature scores 14 dpf. HSPC expression profiles were aggregated within each biological replicate, and signature scores were calculated from literature-informed lymphoid- and myeloid-associated gene sets. For each gene, expression values were standardized across the five mice, and gene-level z-scores were then averaged within each signature. Positive scores indicate expression above the across-mouse mean for the corresponding signature, whereas negative scores indicate expression below the across-mouse mean. Lymphoid-associated genes included *Ikzf1, Foxp1, Irf8, Ighm, Dntt, Satb1, Sox4, Flt3, Notch1, Il7r, Ccr9,* and *Lck*. Myeloid-associated genes included *Cebpa, Csf1r, Mpo, Gfi1, Csf3r, Lmo1, Ccr2,* and *Id2*. Gene sets were adapted from lineage-priming programs described by Ng et al. (2009) and are not intended to represent exhaustive lineage signatures.

| **Sample ID** | **Lymphoid Score** | **Myeloid Score** | **Condition** |
|---|---|---|---|
| Control 1 | -0.08 | -0.02 | Control |
| Control 2 | 1.37 | 1.47 | Control |
| Control 3 | 0.31 | -0.64 | Control |
| Depleted 1 | -0.71 | -0.40 | Depleted |
| Depleted 2 | -0.89 | -0.42 | Depleted |

**Table S11.** Single cell RNA-sequencing mouse specifications. Sample information for single cell RNA-seq, including treatment, condition, sex, genotype, and 4OHT induction status. *FD = Found dead; DTx = diphtheria toxin; 4OHT = 4-hydroxytamoxifen; M = male; F = female.* Mouse that was found dead was excluded from tissue collection.

| **Sample** | **Treatment** | **Condition** | **Sex** | **Genotype** | **4OHT** |
|---|---|---|---|---|---|
| Control 1 | Saline | Control | M | *Cx3cr1* cre ER /+ : *R26* <sup>LSL-tdTomato / LSL-DTR</sup> | Yes |
| Control 2 | Saline | Control | M | *Cx3cr1* cre ER /+ : *R26* <sup>LSL-tdTomato / LSL-DTR</sup> | Yes |
| Control 3 | Saline | Control | F | *Cx3cr1* cre ER /+ : *R26* <sup>LSL-tdTomato / LSL-DTR</sup> | Yes |
| Depleted 1 | DTx | Depleted | M | *Cx3cr1* cre ER /+ : *R26* <sup>LSL-tdTomato / LSL-DTR</sup> | Yes |
| Depleted 2 | DTx | Depleted | F | *Cx3cr1* cre ER /+ : *R26* <sup>LSL-tdTomato / LSL-DTR</sup> | Yes |
| Depleted 3 - FD | DTx | Depleted | M | *Cx3cr1* cre ER /+ : *R26* <sup>LSL-tdTomato / LSL-DTR</sup> | Yes |

